# Thapsigargin induces antiviral responses and limits human metapneumovirus spread from infected to non-infected cells

**DOI:** 10.64898/2026.12.08.772453

**Authors:** Erlend Ravlo, Rakel Rian Sæther, Aleksandr Ianevski, Jørn-Ove Schjølberg, Hilde Lysvand, Kashif Rasheed, Synnøve Algrøy Fjeldstad, Marte Andresen Skjelle, Emil Wiik, Anna Høyem Lademo, Maja Tvedt Dahle, Juho T. Väänänen, Toveann Ahlnäs, Anni I. Nieminen, Anne M. Mäkelä, Magnar Bjørås, Denis E. Kainov

**Author notes:** Equal contribution (Erlend Ravlo, Rakel Rian Sæther). Corresponding author: Denis E. Kainov.

## Abstract

Human metapneumovirus (hMPV) remains an important respiratory pathogen for which no virus-specific antiviral treatment is approved. We investigated thapsigargin (TG) and TG combined with the RNA-polymerase-directed antiviral mindeudesivir (MIN) in human retinal pigment epithelial (RPE) cell and cardiac organoids (hCOs). At a multiplicity of infection of 0.01, TG restricted hMPV-GFP reporter expression to infected RPE cells at concentrations preserving cell viability. These effects were accompanied by transcriptional, protein and extracellular metabolite changes associated with TG-mediated inflammatory, antiviral and endoplasmic-reticulum stress responses. TG reduced both hMPV-GFP and SARS-CoV-2-mCherry infection in A549-ACE2 cells. In hCOs, TG combined with MIN produced a stronger reduction in hMPV-GFP infection than either compound alone. RNA profiling also showed lower hMPV-associated signals under treatment. These findings support further evaluation of TG as a host-directed partner for virus-directed antivirals against RNA viruses.

## Introduction

Human metapneumovirus (hMPV) is an enveloped, negative-sense RNA virus that causes respiratory infections ranging from mild upper respiratory illness to severe bronchiolitis and pneumonia, particularly in young children, older adults and immunocompromised individuals. Although hMPV primarily affects the respiratory tract, extrapulmonary complications have also been reported. Cardiac manifestations include myocarditis and acute heart failure [1–3], while neurological complications include encephalitis, encephalopathy and seizures [4–7]. Detection of hMPV RNA in cerebrospinal fluid or brain tissue in individual cases suggests possible direct neurological involvement, although systemic inflammatory responses may also contribute [4,6,7]. Ocular involvement remains poorly characterized, and evidence from respiratory-virus ocular-tropism studies does not establish direct hMPV infection of human retinal pigment epithelium [8].

Despite its clinical importance, no virus-specific antiviral therapy is currently approved, and treatment remains primarily supportive [9]. The viral RNA-dependent RNA polymerase represents an attractive target for direct-acting antivirals [10]. An alternative or complementary strategy involves targeting host-cell processes required for viral infection and propagation.

Thapsigargin (TG) is a potent inhibitor of the sarco/endoplasmic reticulum Ca^2+^-ATPase (SERCA), which maintains endoplasmic-reticulum calcium homeostasis [11]. SERCA inhibition perturbs intracellular calcium regulation and can trigger endoplasmic-reticulum stress and the unfolded protein response. Previous studies have demonstrated TG-associated antiviral activity against influenza A virus, respiratory syncytial virus, coronaviruses and other viruses [12–17]. These effects have been associated with cellular stress responses, innate antiviral programmes and alterations in viral protein processing or replication. However, the mechanisms appear to differ among viruses, and the contribution of SERCA inhibition versus other TG-associated cellular effects remains incompletely understood. Previous influenza A studies implicated TG-sensitive processes involved in viral protein maturation and trafficking [12], whereas studies of other respiratory viruses have suggested effects at additional stages of infection [13,14].

The present study compared TG with its structural analogue thapsigargicin (TGC) and other structurally distinct SERCA-modulating compounds [18–23] to characterize their effects on hMPV-GFP infection in human RPE cells. TG activity was additionally evaluated against hMPV-GFP and SARS-CoV-2-mCherry in A549-ACE2 cells. Virus passaging assay was used to distinguish initial reporter expression from subsequent infection, while RNA sequencing, protein arrays and extracellular metabolomics were employed to characterize TG-associated host responses in the absence and presence of hMPV. TG was also investigated in combination with mindeudesivir (MIN), a nucleoside analogue with RNA-polymerase-directed antiviral activity [24,25] in RPE cells and human cardiac organoids.

## Materials and methods

### Compounds, viruses, cells and organoids

The compound panel comprised thapsigargin (TG; MedChemExpress, Cat. No. HY-13433), its close structural analogue thapsigargicin (TGC; MedChemExpress, Cat. No. HY-N11691), cyclopiazonic acid (CPA; MedChemExpress, Cat. No. HY-N6771), 2,5-di-tert-butylhydroquinone (BHQ; Selleck Chemicals, Cat. No. S3628), saikosaponin D (SSd; Selleck Chemicals, Cat. No. S5454), and the SERCA activator CDN1163 (MedChemExpress, Cat. No. HY-101455). All compounds were dissolved in dimethyl sulfoxide (DMSO) to prepare 10 mM stock solutions and stored at −20 °C until use.

The recombinant human metapneumovirus (hMPV) NL/1/00 strain expressing green fluorescent protein (hMPV-GFP) was obtained from ViroNovative and Erasmus Medical Center, Rotterdam, the Netherlands [26]. The recombinant human mCherry-expressing SARS-CoV-2/Wuhan (SARS-CoV-2-mCherry) was obtained from Andres Merits [27]. The viruses were propagated in Vero E6 cell monolayers using Dulbecco’s Modified Eagle Medium (DMEM) supplemented with penicillin (100 U/mL), streptomycin (100 µg/mL), 0.2% bovine serum albumin (BSA), 2 mM L-glutamine, and 1 µg/mL TPCK-treated trypsin.

Human hTERT-immortalized RPE cells (ATCC CRL-4000) were grown in DMEM-F12 supplemented with 10% FBS (fetal bovine serum), 100 μg/mL streptomycin, and 100 U/mL penicillin (Pen-Strep). Human adenocarcinoma alveolar basal epithelial A549 cells expressing ACE2 [28] were grown in DMEM supplemented with 10% FBS and Pen-Strep. The cell lines were maintained at 37 °C with 5% CO□ in a humidified atmosphere.

Human induced pluripotent stem cells (iPSCs) were used to generate forebrain, retinal, lung and cardiac organoids. The iPSCs were reprogrammed from human dermal fibroblasts using the CytoTune-iPS 2.0 Sendai Reprogramming Kit (Thermo Fisher Scientific, A16517) according to the manufacturer’s instructions. The cells were maintained in Essential 8 medium (Thermo Fisher Scientific, A1517001) and passaged every 4-5 days using 0.5 mM EDTA (Thermo Fisher Scientific, 15575020).

Forebrain organoids were generated following a modified version of a published protocol [29], with adjustments to the culture medium and culture vessels. Spheroids were cultured in round-bottom 96-well plates (PHC) until day 9 of differentiation. At this stage, the spheroids were approximately 500 µm in diameter and were transferred to Petri dishes, where they were maintained on an orbital shaker. Retinal, lung and cardiac organoids were generated as described by our laboratory [30]. The organoids were collected for infection assays on days 20 and 53 of differentiation, respectively.

### Cell and organoid infection and imaging

Approximately 4 × 10□ cells were seeded per well in 96-well plates. The cells were grown for 24 h in DMEM/DMEM-F12 supplemented with 10% FBS and Pen-Strep. The medium was replaced with medium containing 0.2% BSA, Pen-Strep, and a compound in 3-fold dilutions at 8 different concentrations. No drug was added to the control wells. After 15 min, the cells were infected with virus at an MOI of 0.01 or mock. After 48 or 72 h of infection, fluorescent images of hMPV-GFP and SARS-CoV-2-mCherry-infected cells were taken using EVOS FL Auto 1 Cell Imaging System (Thermo Fisher Scientific, USA). After 48 or 72 h of infection, CellTiter-Glo (CTG, Promega, Madison, WI, USA) assays were performed to measure the viability of hMPV-GFP, SARS-CoV-2-mCherry, and mock-infected cells using the FluoStar Omega plate reader (BMG Labtech). Experiments were repeated with three replicate wells per condition.

The half-maximal effective and cytotoxic concentrations (EC□□ and CC□□) were calculated based on the analysis of fluorescent images or the viability of infected cells, by fitting drug dose-response curves using a four-parameter (4PL) logistic function f(x) as described previously [31]. The relative effectiveness of the drug was defined as the selectivity index (SI = CC□□/EC□□).

Primary RPE cultures were designated P1 and recipient cultures P2. A 1 µL aliquot of P1 supernatant was transferred into P2 cultures containing 100 µL medium, without adding TG separately to the recipient cultures. Secondary GFP expression provided a functional readout of the ability of transferred material to initiate infection.

For combination experiments, RPE cells were treated with different concentrations of TG and MIN and infected with hMPV-GFP (MOI 0.01) or mock. The fluorescence was determined using microscopy and viability was measured using CellTiter-Glo after 72 h of infection. Expected combined inhibition was calculated as Bliss = A + B − A × B, where A and B represent the fractional inhibition by individual compounds. Bliss excess was calculated as observed minus expected inhibition and averaged across 25 non-zero drug combinations.

Lung and forebrain organoids were examined at 72 h post-infection and retinal organoids at 96 h using paired GFP and bright-field/transmitted-light images. For the cardiac-organoid experiment, three organoids were placed per well and assessed at 72 h after hMPV-GFP exposure under vehicle, TG (50 nM), MIN (1 µM) and TG + MIN conditions.

### 3′ RNA sequencing and transcriptomic analysis

Bulk 3′ RNA sequencing was performed through FIMM Genomics, University of Helsinki, using Element Biosciences AVITI with Cloudbreak FS chemistry and paired-end 2 × 75 bp sequencing. The service included RNA quality control, library preparation and generation of gene-level raw count matrices. At 48 h post-infection, untreated mock, TG-treated mock, untreated hMPV-infected and TG-treated hMPV-infected RPE cells were profiled with three biological replicates initially available per group.

For RPE cells, the raw matrix contained 33,704 gene identifiers. Counts were normalized by median-of-ratios size factors; genes failing the ≥1 CPM in at least three samples filter were removed. TG effects were compared as TG versus mock and TG+hMPV versus hMPV. Log□FC values were computed from normalized group means. Exploratory Welch tests on log□-normalized counts with Benjamini-Hochberg correction were used for individual gene displays. References [32,33] describe established gene-set resources and enrichment approaches used in the study.

Organoid host counts were normalized to counts per million nonviral assigned counts (CPM), excluding nine hMPV features, and transformed as log□(CPM + 1). Joint no-drug PCA used the 1,000 most variable shared host features, centred and scaled to unit variance. hLO, hFO and hRO had three libraries per condition; hCO had one RNA-seq library per condition. Cardiac samples formed a separate dataset, so tissue and dataset effects cannot be separated.

Within each replicated model, features with ≥1 CPM in at least three of six libraries were compared using two-sided Welch tests. Exploratory counts required nominal p < 0.05 and an absolute infected-minus-mock mean difference ≥1 log□ unit. Heatmaps show these mean differences.

Cardiac treatment analyses retained features with ≥1 CPM in at least three of eight libraries; PCA used the 1,000 most variable with the same scaling. Drug responses were descriptive differences in log□(CPM + 1) versus infection-matched vehicle.

## Protein-array analysis

Host-protein profiles at 48 h were assessed with the Human NF-κB Pathway Array (ARY029), Human XL Cytokine Array (ARY022B) and Human Cell Stress Array (ARY018; R&D Systems). For each analyte, printed duplicate spots were averaged after local-background correction and normalized to membrane reference spots. Changes were calculated as log□(signalTG / signalmock) and log□(signalTG+hMPV / signalhMPV). Values below the reference threshold were labelled “low” rather than assigned an arbitrary fold change. One membrane per condition was available; printed spots represent technical duplicates.

### Metabolomics profiling and metabolite-set enrichment analysis

Metabolomic profiling was performed at the Helsinki Metabolomics Center (HMC, University of Helsinki; project HMC-26-051). 24 culture-medium samples representing eight experimental conditions with three replicates each were selected for analysis. Metabolites were extracted from 90 µL cell culture media with 400 µL of cold extraction solvent (Acetonitrile:Methanol:Milli-Q Water; 40:40:20, LS-MS grade, Thermo Fischer Scientific), vortexed for 2 min and centrifuged at 14,000 rpm for 5 min at 4 °C. Supernatants were processed using a Phee phospholipid-removal plate, and 250 µL of each filtrate was evaporated under nitrogen. Finally, dried samples were reconstituted in 40 µL of extraction solvent and 2 µL were injected randomized into a Thermo Vanquish UHPLC system coupled to a Q-Exactive Orbitrap MS equipped with a heated electrospray ionization (H-ESI) source probe (Thermo Fischer Scientific). Chromatographic separation was performed with a SeQuant ZIC-pHILIC column (2.1×100 mm, 5-μm particle; Merck), flow rate of 0.100 ml/minutes and mobile phase gradient with 20 mM ammonium hydrogen carbonate, adjusted to pH 9.4 with ammonium solution (25%) as mobile phase A and Acetonitrile as mobile phase B, 0-2 min 80 % B, 2-17 min 80-20 % B, 17-24 min 80 % B. The column oven and auto-sampler temperatures were set to 40 ± 3 °C and 5 ± 3 °C, respectively. Scanning was performed with MS1 mode, mass range from 55 to 825 m⁄z using polarity switching and the following settings: resolution of 70,000, spray voltages of 4250 V for positive mode and 3250 V for negative mode, sheath gas flow rate of 25 arbitrary units (AU), auxiliary gas flow rate of 15 AU, sweep gas flow rate of 0, capillary temperature of 275°C, and S-lens RF level of 50.0. The instrument was controlled with the Xcalibur 4.1.31.9 software (Thermo Fischer Scientific). The metabolite annotations and integrations were done with the TraceFinder 5.2 software (Thermo Fischer Scientific) using confirmed retention times by inhouse standard library (MSMLS-1EA, Merck) and compound m/z. The instrument operation was monitored throughout the run using pooled Quality Control (QC) sample prepared by pooling 5 µL from each suspended sample and interspersed throughout the run as every 10th sample with the blank (extraction solvent). The data processing was monitored for peak quality (poor chromatography) and RSD > 20 % of pooled QC and background % >20 % noise (mean pooled QC/blank) and noted down. Metabolites with any missing value among the 24 selected samples were excluded without imputation. For each retained metabolite, mean normalized intensity was calculated from three replicates per condition, and log□FC was calculated as log□(mean treatment/mean control). Welch’s t-tests were performed on log□-transformed intensities, with Benjamini-Hochberg correction applied separately to each comparison.

Exploratory metabolite-set enrichment analysis (MSEA) was performed using the approach described by Kankainen et al. [34]. Metabolites were ranked using signed Welch t-statistics. Ten manually curated functional metabolite sets containing at least three measured metabolites were evaluated using a weighted running-sum enrichment statistic and 10,000 random metabolite-set permutations preserving set size. Normalized enrichment scores (NES) were calculated relative to the corresponding permutation distributions, and empirical P-values were adjusted using the Benjamini-Hochberg procedure. Incremental MIN effects were calculated in four infection- and TG-matched contrasts: MIN vs mock, MIN+hMPV vs hMPV, TG+MIN vs TG, and TG+MIN+hMPV vs TG+hMPV.

## Results

### TG and TGC suppress hMPV-GFP reporter expression in RPE cells, unlike other tested SERCA modulators

Non-malignant retinal pigment epithelial (RPE) cells were selected as an experimentally tractable human cell model that has been used in antiviral investigations [35] and supported hMPV-GFP reporter expression in the present study, enabling parallel fluorescence imaging, viability and host-response analyses.

TG and its structural analogue TGC markedly reduced hMPV-GFP fluorescence in RPE cells, with preliminary EC□□ estimates below 0.03 µM (Figure 1A-C; Table S2). At a low multiplicity of infection (MOI 0.01), GFP expression remained detectable in initially infected cells, whereas subsequent expansion of GFP-positive infection was strongly restricted by TG. Similar TG and TGC phenotypes suggest that their modest structural difference does not abolish the observed antiviral reporter effect. In contrast, CPA, BHQ, saikosaponin D and CDN1163 did not produce comparable selective reporter suppression.

**Figure 1.**
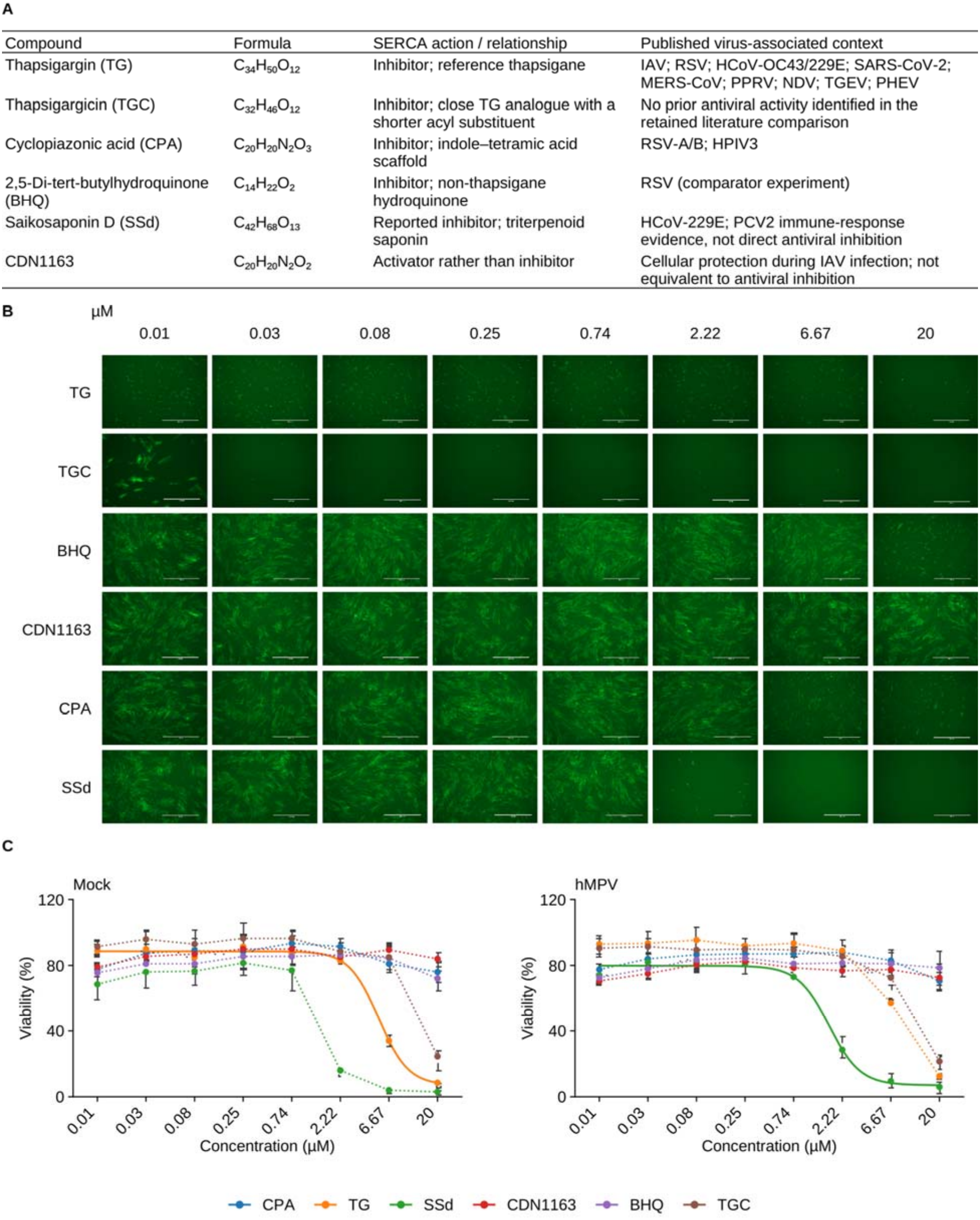
SERCA-modulating compounds and anti-hMPV reporter phenotypes. (A) Descriptive comparison of the six compounds, including chemical formula, SERCA action, structural relationship and previously reported virus-associated context. Full compound names and references are in Supplementary Table S3; host-cell protection is not equated with direct antiviral inhibition. (B) RPE hMPV-GFP fields across the concentration series; matched bright-field images are in Supplementary Figure S1. Scale bar 1000 µm. (C) Mock and hMPV-exposed RPE viability profiles (n = 3; SD).

Matched bright-field images and viability assays showed that TG- and TGC-associated GFP reduction occurred at concentrations preserving short-term cell viability (Figure 1B,C; Figure S1). TGC maintained approximately 80-95% viability up to 6.67 µM, whereas TG caused greater viability loss at this concentration. Graph-derived CC□□ estimates were approximately 4.7 µM for TG, 12.8 µM for TGC and 1.2 µM for saikosaponin D, while CC□□ exceeded 20 µM for CPA, BHQ and CDN1163 (Supplementary Table S2).

Together, these findings indicate that TG and TGC restrict hMPV-GFP reporter expansion at concentrations preserving cell viability, a phenotype not reproduced by the other tested SERCA-modulating compounds.

### TG reduces hMPV-GFP and SARS-CoV-2-mCherry reporter signals in A549-ACE2 cells

To determine whether TG-associated antiviral activity extends beyond RPE cells, A549-ACE2 cultures were infected with recombinant hMPV-GFP or SARS-CoV-2-mCherry. TG markedly reduced both GFP and mCherry fluorescence, with apparent EC□□ estimates of approximately 0.0081 µM and 0.0066 µM, respectively (Figure 2A). Across the tested TG concentrations (0-1 µM), mock- and hMPV-infected cultures generally retained 65-100% cell viability, with CC□□ exceeding 1 µM in mock cells (Figure 2B; Figure S2). SARS-CoV-2-infected cultures showed substantially lower viability in the absence of TG, consistent with virus-induced cytotoxicity. Together, these findings extend the TG-associated antiviral reporter phenotype to a second human cell model and another respiratory RNA virus.

**Figure 2.**
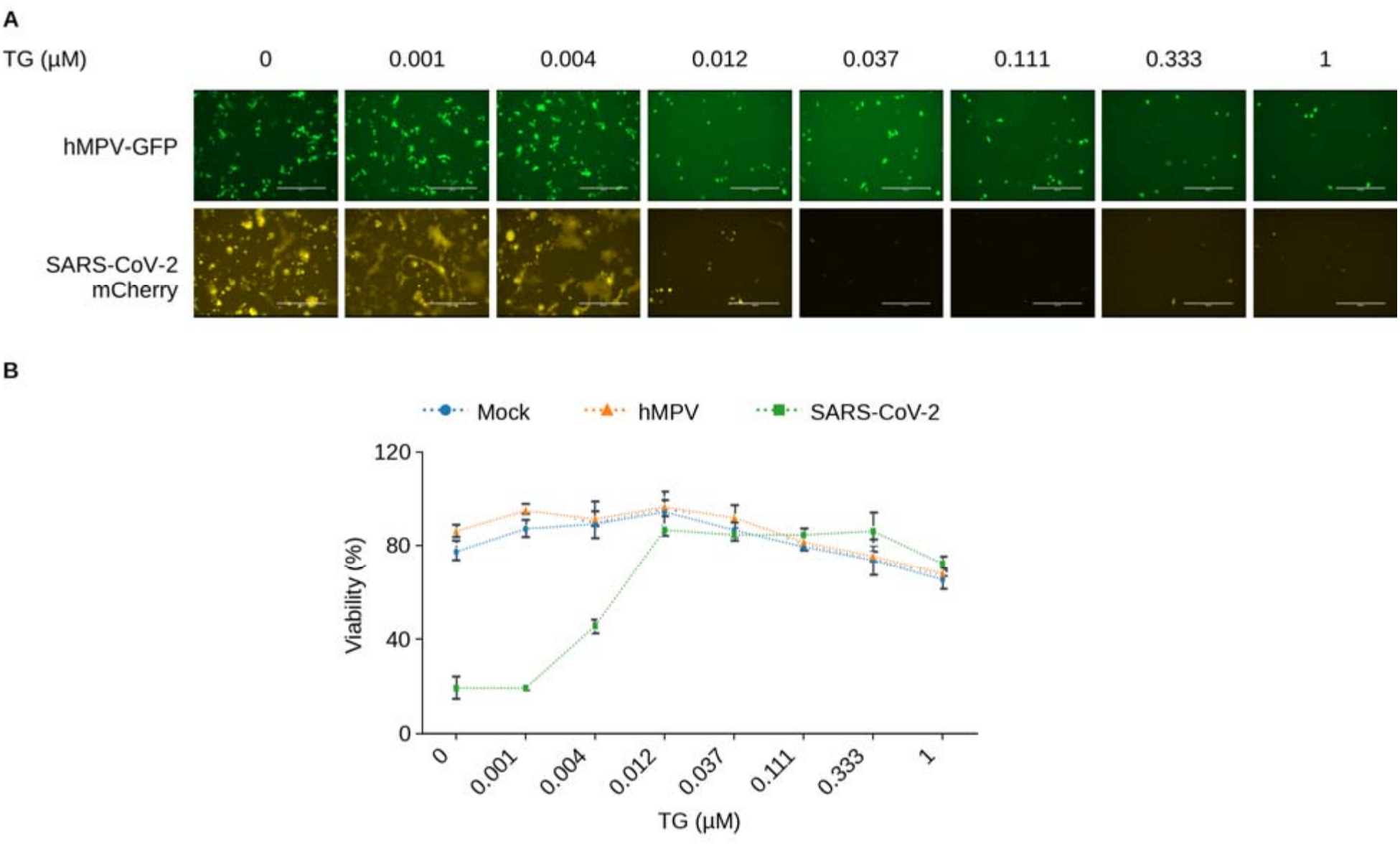
TG-associated reporter reduction and viability in A549-ACE2 cells. (A) hMPV-GFP and SARS-CoV-2-mCherry fields at 72 h post-infection, MOI 0.01, across the indicated TG concentrations. Scale bar 400 µm. Bright-field images are in Supplementary Figure S2. (B) Mean cell viability (n = 3; SD).

### TG reduces the ability of virus to spread to neighboring RPE cells

We observed that at a MOI 0.01, hMPV-mediated GFP expression remained detectable, but markedly restricted by TG (Figure 1). Transfer of 1 µL of supernatant from TG-treated hMPV-infected primary (P1) cultures into 100 µL of recipient medium resulted in no detectable secondary (P2) infection of RPE cells (Figure 3A). In contrast, supernatants from untreated infected P1 cultures produced detectable GFP signal in P2. This effect was less pronounced when TG treatment was initiated after infection. CellTiter-Glo assays showed that cell viability was almost preserved in both P1 and P2 cultures (Figure 3B). Thus, TG reduced the ability of virus to initiate secondary infection when given before or simultaneously with infection.

**Figure 3.**
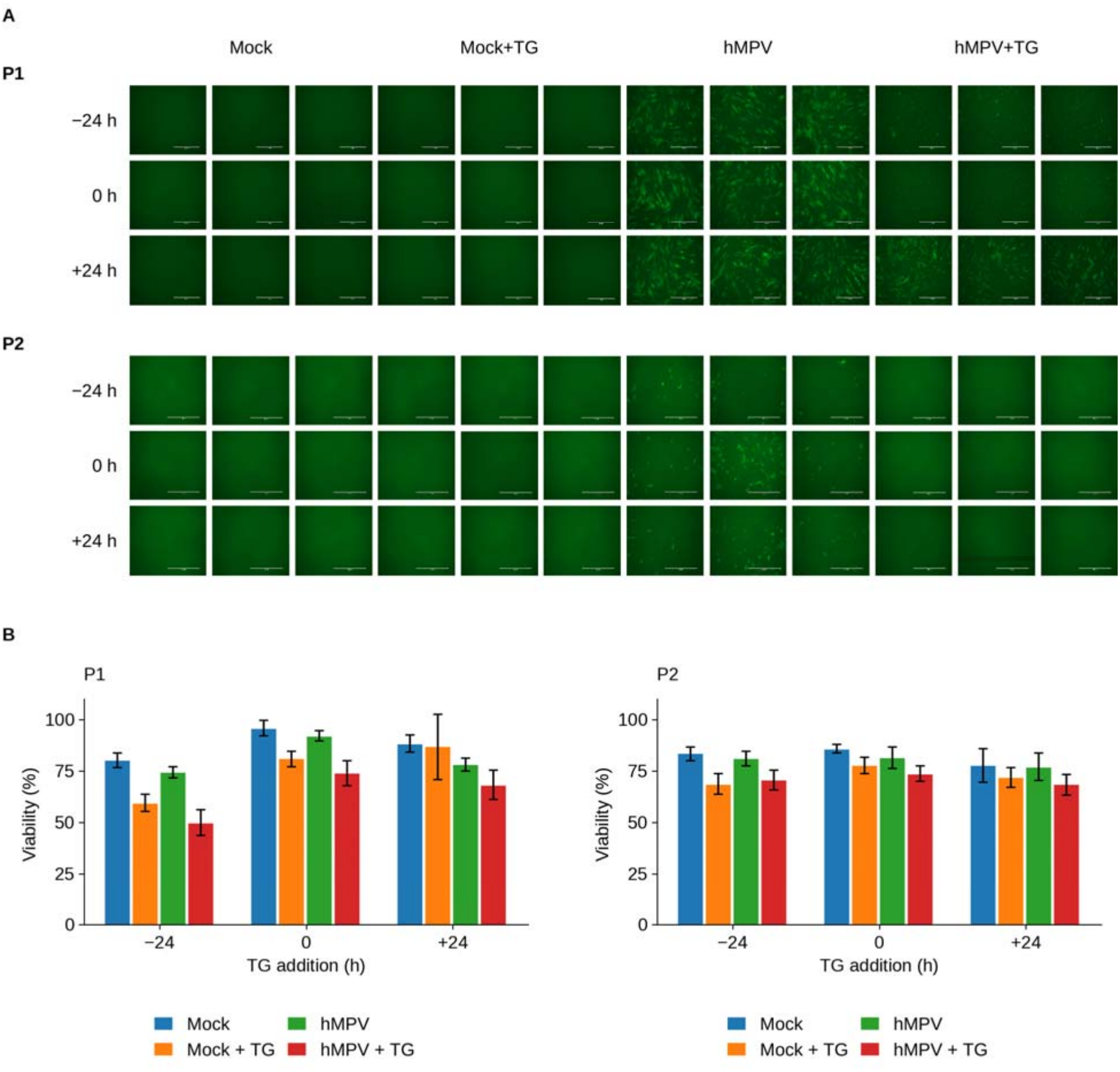
Primary reporter expression and secondary infection. (A) P1/P2 hMPV-GFP fields under the indicated treatment timings. Recipient cultures received 1 µL of P1 supernatant into 100 µL medium without separately added TG; carryover was not excluded. (B) Grouped bar plots for P1 and P2 cell viability. (n = 3; SD)

### TG alters host molecular profiles and reduces hMPV-associated RNA in RPE cells

Transcriptomic profiles showed higher inflammatory, antiviral and ER-stress-associated transcripts and lower proliferation-associated transcripts after TG treatment in both uninfected and hMPV-infected RPE cells (Figure 4A). IL6 and CXCL1–3 increased by approximately 4–6 log□ units, while IFIT2, IFIT3, HSPA5, DDIT3 and HERPUD1 increased and MKI67 and TOP2A decreased. Mean changes in predefined representative gene groups were positive for inflammatory, interferon-related and unfolded-protein-response programmes (Figure 4B).

**Figure 4.**
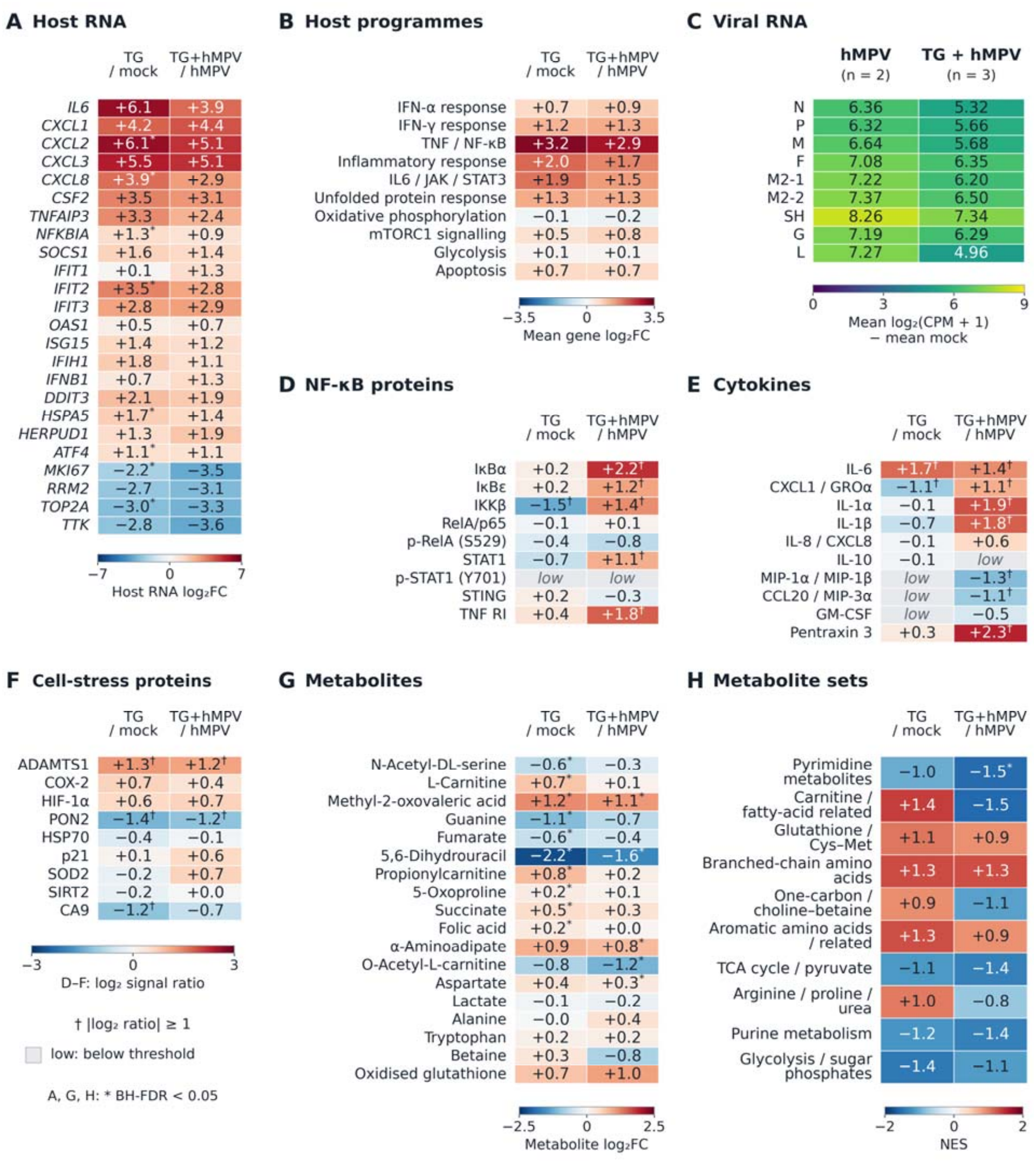
TG-associated host responses and viral RNA in RPE cells. Unless indicated, contrasts are TG versus mock and TG + hMPV versus hMPV. (A) Selected host-gene log FC from normalized RNA-seq counts (n = 3 biological replicates per condition; exploratory Welch tests of log -normalized counts). (B) Mean log FC of predefined representative gene groups. (C) Nine viral RNA features (N, P, M, F, M2-1, M2-2, SH, G and L) in untreated and TG-treated infected cells: mean log (CPM + 1) minus the same untreated-mock mean for each feature, with CPM normalized to nonviral assigned counts (n = 2 and 3, respectively; low-depth sample A8 excluded). (D–F) NF-κB, cytokine and cell-stress protein-array log signal ratios, respectively; one membrane per condition with technical duplicate spots. †, |log ratio| ≥ 1; low, signal below the retained display threshold. Membranes are shown in Figures S3–S5. (G) Selected extracellular-metabolite log ratios of mean normalized intensities (n = 3 per condition). (H) Exploratory metabolite-set enrichment; positive and negative normalized enrichment scores (NES) indicate enrichment towards higher and lower TG-associated signals, respectively. Asterisks in A, G and H indicate Benjamini–Hochberg FDR < 0.05.

After normalization to nonviral assigned counts and subtraction of the same untreated-mock mean log□(CPM + 1), TG-treated infected cells showed lower abundance of all nine hMPV RNA features, with decreases of approximately 0.7–2.3 log□ units (Figure 4C).

Descriptive protein arrays showed higher IL-6 signals in both backgrounds (log□ ratios +1.7 without infection and +1.4 during infection), consistent with the direction of the IL6 RNA change (Figure 4D–F; Figures S3–S5). IKKβ decreased without infection (−1.5) but increased during infection (+1.4), whereas ADAMTS1 increased and PON2 decreased in both backgrounds. Other protein responses differed by infection background, including increased IκBα, IκBε and STAT1 during infection.

Extracellular metabolomics retained 112 of 121 detected metabolites and identified 10 TG-associated changes in uninfected cultures and five in infected cultures at Benjamini–Hochberg FDR < 0.05 (Figure 4G). Methyl-2-oxovaleric acid increased and 5,6-dihydrouracil decreased in both backgrounds, while O-acetyl-L-carnitine decreased during infection (log□FC −1.15). Exploratory metabolite-set enrichment analysis identified negative enrichment of pyrimidine metabolites in infected cultures (NES −1.53, FDR = 0.016), with no set reaching FDR < 0.05 in uninfected cultures (Figure 4H).

### TG-MIN combination reduces hMPV-GFP and hMPV-associated RNA with limited additional host transcriptional and metabolic effects

Fluorescent microscopy examined the TG-MIN combined anti-hMPV (moi 0.1) effects of two pharmacologically distinct antiviral compounds in RPE cells (Figure 5A). Mock-cell viability remained above 50% at drug concentrations up to 1 and 5 µM, supporting a tested-range CC□□>5 µM (Figure 5B; Table S2). Several TG-MIN combinations reduced reporter fluorescence while preserving cell viability. Bliss analysis yielded a mean excess inhibition of approximately 7.1 percentage points across 25 non-zero TG–MIN combinations, suggesting a modest greater-than-expected combined effect.

**Figure 5.**
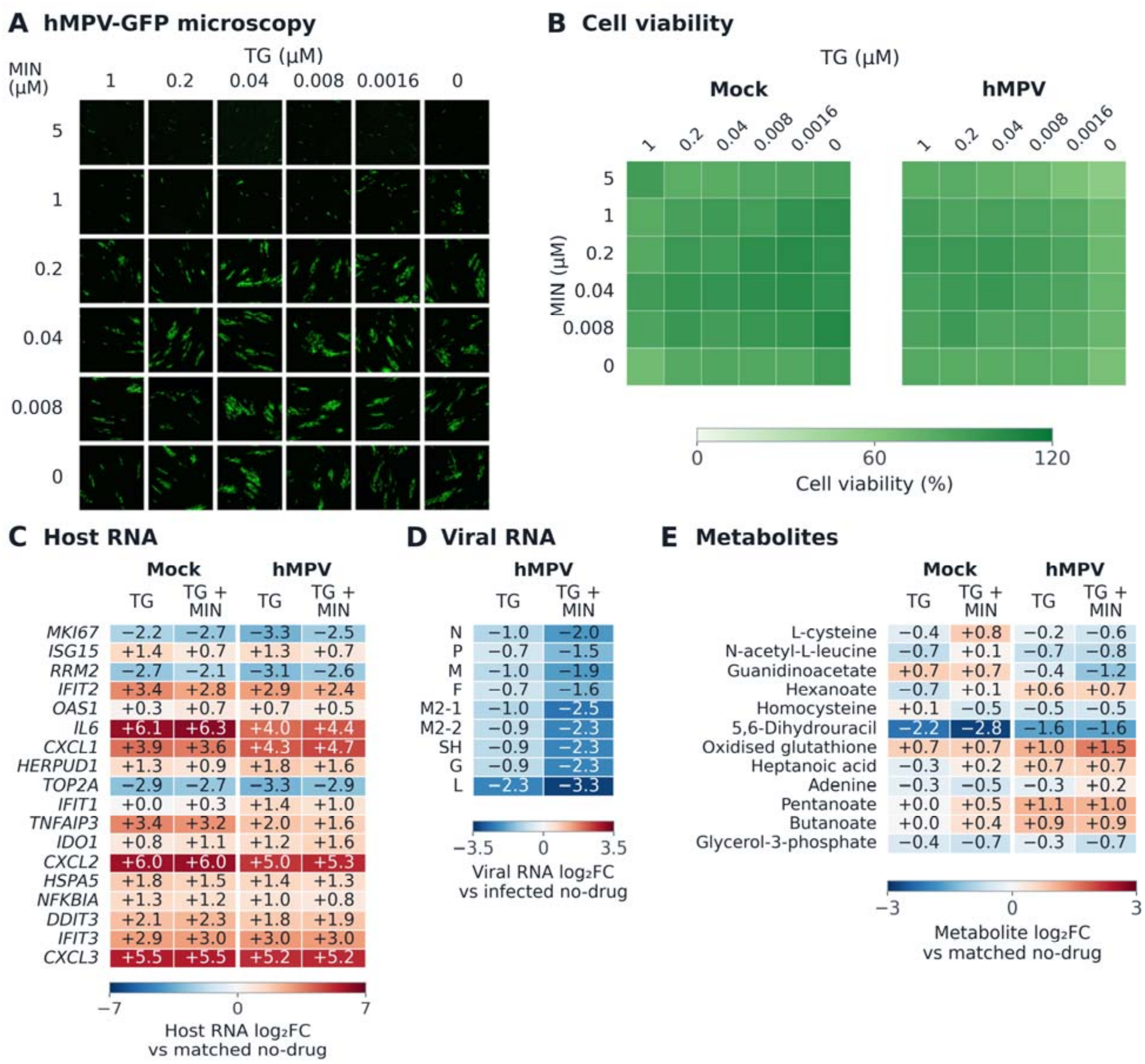
Effects of mindeudesivir (MIN) alone and in combination with thapsigargin (TG) in RPE cells. (A) Representative hMPV-GFP microscopy across the MIN × TG concentration matrix (µM). The TG-free MIN series was used for the exploratory reporter-response estimates in Supplementary Tables S1 and S2. (B) CellTiter-Glo viability matrices for mock- and hMPV-infected RPE cells. TG concentrations are shown across the top and MIN concentrations along the left; both matrices use the same 0-120% viability scale. (C) Selected TG-responsive host transcripts in mock-infected and hMPV-infected cells treated with TG or TG + MIN. Values are log fold changes relative to the infection-matched no-drug control. Genes were selected to illustrate the largest MIN-associated changes on the TG background. None of the displayed genes reached FDR < 0.05 in the direct TG + MIN versus TG comparisons. (D) hMPV-associated RNA abundance in infected RPE cells treated with TG or TG + MIN. All nine viral RNA features (N, P, M, F, M2-1, M2-2, SH, G and L) are shown as log fold changes relative to the infected no-drug control after normalization to nonviral assigned counts. (E) Selected extracellular metabolites in mock-infected and hMPV-infected cells treated with TG or TG + MIN. Values are log fold changes relative to the infection-matched no-drug control, calculated from mean LC-MS intensities (n = 3 per condition). Of 121 detected metabolites, 112 were retained after exclusion of incomplete measurements. Metabolites were selected by the largest absolute TG + MIN versus TG change in either infection background; none reached FDR < 0.05 in the direct TG + MIN versus TG comparisons.

To determine whether MIN altered the TG-associated host response, selected transcripts were compared under TG and TG-MIN treatment in mock-infected and hMPV-infected cells (Figure 5C). The dominant TG-associated inflammatory and stress-response patterns were largely retained after addition of MIN. For example, IL6 remained strongly increased in both mock cells (log□FC +6.1 with TG and +6.3 with TG+MIN) and infected cells (+4.0 and +4.4, respectively), while CXCL2 remained similarly elevated. In contrast, selected antiviral transcripts showed modest attenuation after adding MIN, including IFIT2 (+3.4 to +2.8 without infection and +2.9 to +2.4 during infection) and ISG15 (+1.4 to +0.7 and +1.3 to +0.7, respectively). None of the displayed transcripts reached FDR <0.05 in the direct TG+MIN versus TG comparisons, indicating limited detectable additional host-transcriptional effects of MIN on the TG background.

Analysis of hMPV-associated RNA provided a complementary virological readout (Figure 5D). TG alone reduced all nine viral RNAs relative to the infected no-drug control, with log□ fold changes ranging from −0.65 to −2.32. Addition of MIN further reduced every viral feature, yielding log□ fold changes from −1.54 to −3.26. N RNA decreased from −1.03 with TG to −2.01 with TG+MIN, while L RNA decreased from −2.32 to −3.26. Across the nine viral features, TG+MIN was approximately 0.85-1.51 log□ units lower than TG alone. Thus, MIN produced a clear additional reduction in hMPV-associated RNA abundance on the TG background, although these RNA-seq measurements do not constitute infectious-virus titres or establish pharmacological synergy.

Extracellular metabolomic profiling showed a different pattern (Figure 5E). TG-associated metabolite changes were generally retained after addition of MIN, with several condition-dependent shifts, including L-cysteine, guanidinoacetate, oxidised glutathione and selected short-chain fatty-acid-related metabolites. However, none of the 112 retained metabolites reached FDR <0.05 in the direct TG+MIN versus TG comparisons in either mock-infected or hMPV-infected cells. Thus, the additional metabolic effect of MIN on the TG background was limited at the measured extracellular-metabolite level.

Together, these findings show that MIN further reduces hMPV-GFP reporter expression and hMPV-associated RNA abundance in TG-treated cells while producing comparatively limited additional changes in the measured TG-associated host transcriptomic and extracellular metabolomic profiles.

### TG-MIN combination reduces hMPV-GFP reporter expression in cardiac organoids

hMPV-GFP fluorescence was detected in lung, forebrain and cardiac organoids at 72 h post-infection and in retinal organoids at 96 h post-infection (Figures S6 and 6A), documenting viral reporter expression across several human organoid models. Transcriptomic analysis revealed organoid-dependent host responses, with stronger induction of selected interferon-associated genes in lung organoids (Figure S7A–C). Cardiac samples showed higher SOCS3, IFITM1 and IFITM2 and lower IFIT1 signals in the descriptive infection comparison (Figure S7C). hMPV-associated RNA counts varied across organoid models and sequencing depths (Figure S7D). Metabolomic profiling revealed distinct infection-associated changes in lung, forebrain and retinal organoids, suggesting tissue-dependent metabolic responses to hMPV infection (Figure S8).

hCOs were used to evaluate the antiviral activity of TG (50 nM) and MIN (1 µM), individually and in combination, against hMPV-GFP. At 72 h post-infection, both compounds reduced GFP fluorescence, while their combination left little to no detectable GFP signal in representative images (Figure 6A). Exploratory image-based quantification suggested a greater reduction in GFP fluorescence with TG–MIN than with either compound alone. However, the combined effect did not exceed Bliss independence expectations. Bright-field images showed preserved organoid morphology.

**Figure 6.**
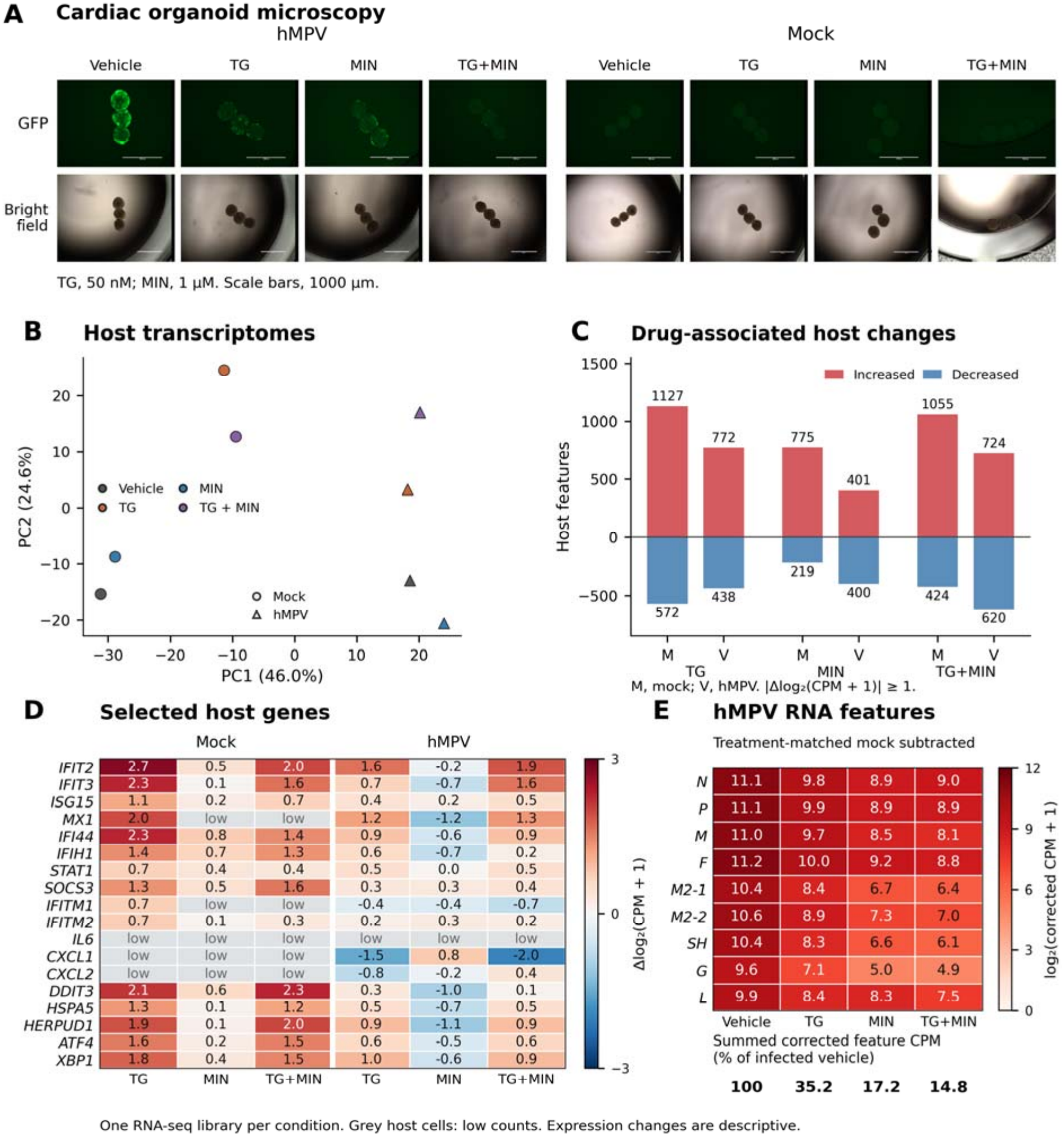
TG and MIN effects on hMPV-GFP and transcriptomes in human cardiac organoids. (A) Matched EVOS GFP and bright-field images at 72 h post-infection; three organoids per well. Left four columns, hMPV; right four columns, mock; rows show GFP and bright field. Treatments: vehicle, TG (50 nM), MIN (1 µM) and TG + MIN. Scale bar 1000 µm. (B) PCA of eight host transcriptomes using the 1,000 most variable retained features after log (CPM + 1) transformation and feature scaling. (C) Host-feature counts with absolute treatment-associated changes ≥1 log (CPM + 1) unit versus infection-matched vehicle. (D) Selected host genes in the same comparisons; grey “low” cells have fewer than 10 raw counts in both compared libraries. (E) Viral RNA features in the four infected conditions after subtracting treatment-matched mock CPM as nonspecific background. Colours and labels indicate log (background-corrected CPM + 1); the scale is 0–12. CPM denominators comprise nonviral assigned counts. The viral-feature sum is a composite, not a count of distinct transcripts or genomes. Each condition has one RNA-seq library; transcriptomic panels are descriptive without inferential testing.

In cardiac organoids, TG-associated host responses differed between mock and infected conditions (Figure 6B–D). IFIT2 increased with TG in both backgrounds (+2.7 and +1.6 log□(CPM + 1) units, respectively), whereas the DDIT3 increase was greater in mock (+2.1) than infected samples (+0.3). HSPA5 and HERPUD1 also increased with TG-containing treatments.

hMPV-feature CPM was lower with TG, MIN and TG + MIN by 64.8%, 82.8% and 85.2%, respectively, relative to infected vehicle (Figure 6E). These RNA profiles complement the microscopy and support treatment-associated reductions in viral RNA signals.

## Discussion

TG and its close structural analogue TGC reduced hMPV-GFP reporter expression in RPE cells at concentrations preserving viability, whereas other tested SERCA modulators did not reproduce this selective phenotype. TG also suppressed hMPV-GFP and SARS-CoV-2-mCherry signals in A549-ACE2 cells, consistent with reports of TG activity against respiratory viruses [12–17]. The differing activities of SERCA-modulating compounds indicate that SERCA inhibition alone cannot yet explain the anti-hMPV phenotype.

A key observation was that TG restricted virus spread from infected to non-infected cells. Supernatants from TG-treated primary cultures initiated substantially less GFP-positive infection in untreated recipient cultures (P1 to P2).

Multi-omics analyses showed that TG induced antiviral, inflammatory and ER-stress-associated responses in both uninfected and infected RPE cells. IFIT2, IFIT3, ISG15, IL6, CXCL1–3, DDIT3, HSPA5 and HERPUD1 increased, while proliferation-associated transcripts decreased. IL6 induction was supported at the protein level; other RNA-protein relationships were infection-dependent, and increased STAT1 abundance did not establish functional interferon activation. Extracellular metabolomics identified reduced 5,6-dihydrouracil and increased methyl-2-oxovaleric acid in both backgrounds, with a pyrimidine-related enrichment signal during infection. These data identify associated host responses, not causal antiviral pathways or intracellular metabolic flux.

Mindeudesivir (MIN), an intracellularly activated polymerase-directed nucleoside analogue [24,25], complemented TG-associated reporter suppression in RPE cells. Adding MIN further reduced all nine measured hMPV-associated RNA features, while causing relatively limited additional changes in selected host transcripts and extracellular metabolites. Exploratory image-based Bliss excess in RPE cells was approximately +7.1 percentage points, but this single-image estimate does not establish synergy. In cardiac organoids, TG (50 nM) plus MIN (1 µM) left little to no detectable GFP in representative images at 72 h, a stronger visible reduction than either agent alone; the preliminary organoid Bliss estimate did not exceed independence expectations. The cardiac transcriptomic profiles also showed lower background-corrected hMPV RNA signals and treatment-associated host responses.

The proposed therapeutic virotyping model (Figure 7) assigns MIN to viral RNA polymerization (N2) and TG primarily to ER-stress-associated host responses (H3), accompanied by interferon-related, antiviral-effector and inflammatory annotations (H1, H2 and H4) [36]. TG-associated changes in uninfected cells may reduce permissiveness, while effects in infected cells may also contribute to restriction of propagation. Together with MIN-mediated polymerase inhibition, these responses offer a hypothesis for the reduced ability of primary-culture material to initiate secondary infection. The H annotations describe observed signatures rather than proven antiviral mechanisms; viral protein processing/proteostasis (P4), suggested by earlier influenza and coronavirus work [12,14], remains an unverified alternative.

**Figure 7.**
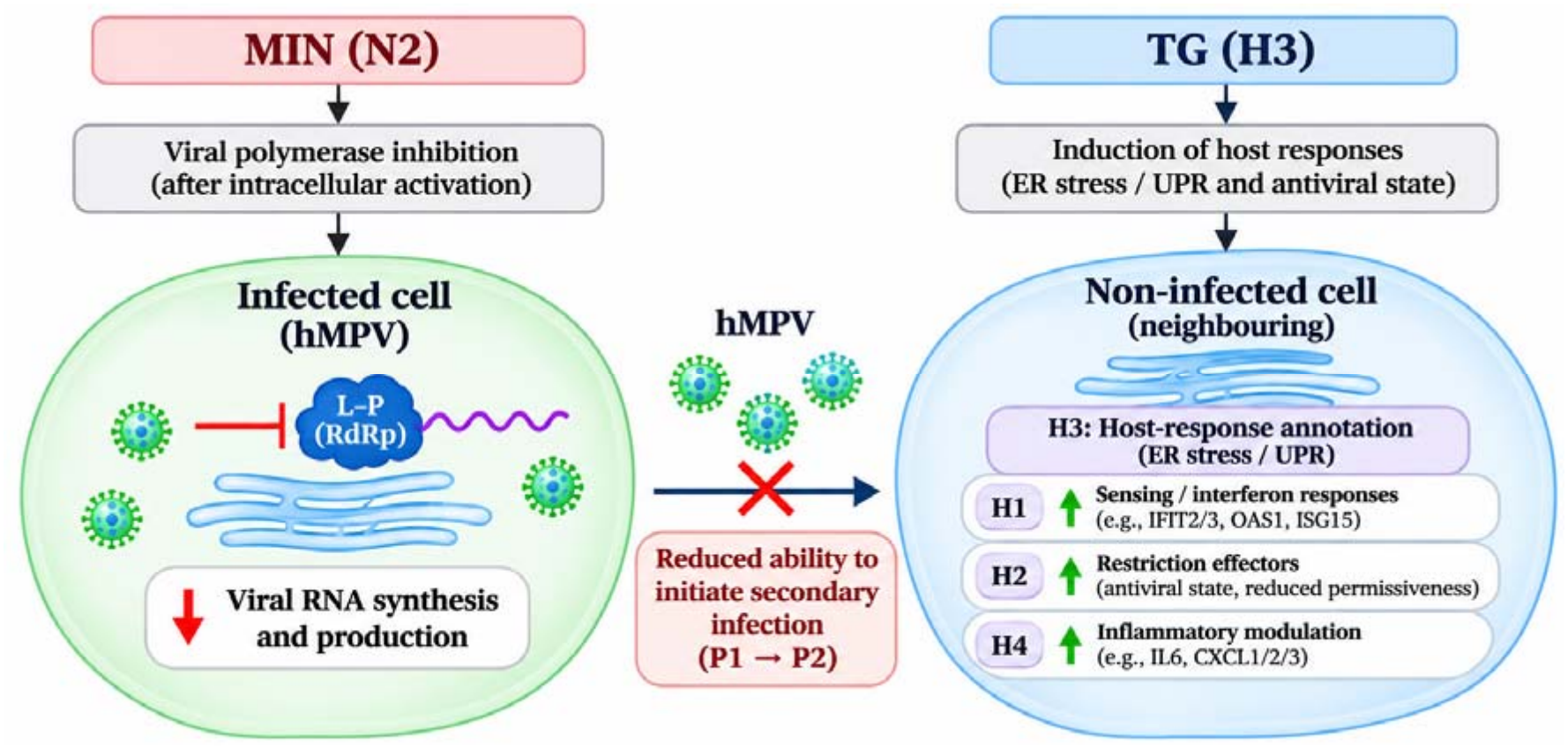
Therapeutic virotyping framework for combined thapsigargin and mindeudesivir activity against hMPV. Mindeudesivir (MIN) inhibits viral RNA polymerization following intracellular activation in infected cells (N2), reducing viral RNA synthesis. Thapsigargin (TG) induces ER-stress-associated host responses (H3), accompanied by interferon-related, antiviral effector and inflammatory signatures (H1, H2 and H4 annotations) in both infected and non-infected cells. These complementary interventions are associated with a markedly reduced ability of virus from infected cell to spread to neighboring non-infected cells (P1 to P2). The crossed arrow illustrates reduced secondary infection rather than complete blockade of viral transmission.

Translation will require a clearer mechanism and a therapeutic window. MIN has reported activity against RSV [37] and human pharmacokinetic and clinical trial data [38,39], whereas the TG-derived prodrug mipsagargin was studied in a different clinical setting and was associated with renal toxicity [40]. The improved short-term tolerance of TGC merits investigation but does not establish safety. Prior oral MIN efficacy against hMPV in mice [25] provides a benchmark for testing added benefit. Future work should quantify infectious-virus titres and drug carryover, perturb candidate host pathways, test human airway models, and assess pulmonary and cardiac safety and exposure before animal combination studies.

## Conclusion

TG and TGC reduced hMPV-GFP reporter expression in RPE cells, unlike the other tested SERCA modulators. TG also reduced respiratory-virus reporter signals in A549-ACE2 cells and markedly decreased the ability of primary-culture supernatants to initiate secondary hMPV infection despite detectable initial viral reporter expression. Integrated transcriptomic, protein-array and extracellular metabolomic analyses revealed TG-associated inflammatory, antiviral, ER-stress and metabolic changes, with concordant IL6 transcript and IL-6 protein responses. These observations identify candidate host processes. In cardiac organoids, TG combined with MIN produced a stronger visible reduction in hMPV-GFP fluorescence than either treatment alone, accompanied by lower hMPV-associated RNA signals. Together, the findings support further investigation of TG-associated host responses in combination with virus-directed antivirals, while the specific molecular mechanisms, pharmacological interactions and therapeutic safety remain to be established.

## Acknowledgements

The facilities and expertise of the Helsinki Metabolomics Center, supported by the Faculty of Medicine of the University of Helsinki, HiLIFE and Biocenter Finland, are gratefully acknowledged.

## CRediT authorship contribution statement

Investigation: Erlend Ravlo, Rakel Rian Sæther, Aleksandr Ianevski, Jørn-Ove Schjølberg, Hilde Lysvand, Kashif Rasheed, Synnøve Algrøy Fjeldstad, Marte Andresen Skjelle, Emil Wiik, Anna Høyem Lademo, Maja Tvedt Dahle, Juho T. Väänänen, Toveann Ahlnäs and Denis Kainov. Supervision: Anni I. Nieminen, Anne M. Mäkelä, Magnar Bjørås, Denis E. Kainov. Writing - review and editing: All authors. All authors reviewed, revised and approved the final manuscript.

## Data availability

Data supporting the findings are presented in the manuscript and Supplementary Materials, including representative bright-field images, exploratory compound-response data, protein-array images and densitometry, and processed transcriptomic and metabolomic analyses. Raw RNA sequencing data are available in the NCBI Gene Expression Omnibus (GEO) under accession numbers GSE356173 and GSE356172.

## Ethics approval and consent to participate

Not applicable.

## Declaration of generative AI and AI-assisted technologies in the manuscript preparation process

ChatGPT (OpenAI) was used to assist with analysis scripting, data visualization and language editing. The authors reviewed and edited all relevant content and take full responsibility for the scientific interpretation and final published article.

## References

[1] Weinreich MA, Jabbar AY, Malguria N, Haley RW. New-onset myocarditis in an immunocompetent adult with acute metapneumovirus infection. Case Rep Med. 2015;2015:814269. doi:10.1155/2015/814269.

[2] Al Hennawi H, Khan A, Shpilman A, Mazzoni JA. Acute myocarditis secondary to human metapneumovirus: a case series and mini-review. Glob Cardiol Sci Pract. 2024;2024(6):e202452. doi:10.21542/gcsp.2024.52.

[3] Loubet P, Guitton S, Rolland S, et al. Characteristics of human metapneumovirus infection compared to respiratory syncytial virus and influenza infections in adults hospitalized for influenza-like illness in France, 2012-2022. J Infect Dis. 2025;232(Suppl 1):S93–S100. doi:10.1093/infdis/jiaf082.

[4] Schildgen O, Glatzel T, Geikowski T, et al. Human metapneumovirus RNA in encephalitis patient. Emerg Infect Dis. 2005;11(3):467–470. doi:10.3201/eid1103.040676.

[5] Mori A, Kawano Y, Hara S, Numoto S, Kurahashi H, Okumura A. A nationwide survey of human metapneumovirus-associated encephalitis/encephalopathy in Japan. Brain Dev. 2023;45(4):197–204. doi:10.1016/j.braindev.2023.01.001.

[6] Sánchez Fernández I, Rebollo Polo M, Muñoz-Almagro C, et al. Human metapneumovirus in the cerebrospinal fluid of a patient with acute encephalitis. Arch Neurol. 2012;69(5):649–652. doi:10.1001/archneurol.2011.1094.

[7] Jeannet N, van den Hoogen BG, Schefold JC, Suter-Riniker F, Sommerstein R. Cerebrospinal fluid findings in an adult with human metapneumovirus-associated encephalitis. Emerg Infect Dis. 2017;23(2):370. doi:10.3201/eid2302.161337.

[8] Belser JA, Rota PA, Tumpey TM. Ocular tropism of respiratory viruses. Microbiol Mol Biol Rev. 2013;77(1):144–156. doi:10.1128/MMBR.00058-12. PMID:23471620.

[9] Centers for Disease Control and Prevention. About human metapneumovirus. Updated 10 February 2026. cdc.gov/human-metapneumovirus/about/index.html (accessed 22 October 2026).

[10] Pan J, et al. Structure of the human metapneumovirus polymerase phosphoprotein complex. Nature. 2020;577:275–279. doi:10.1038/s41586-019-1759-1.

[11] Wictome M, Henderson I, Lee AG, East JM. Mechanism of inhibition of the calcium pump of sarcoplasmic reticulum by thapsigargin. Biochem J. 1992;283:525–529. doi:10.1042/bj2830525.

[12] Goulding LV, Yang J, Jiang Z, et al. Thapsigargin at non-cytotoxic levels induces a potent host antiviral response that blocks influenza A virus replication. Viruses. 2020;12:1093. doi:10.3390/v12101093.

[13] Al-Beltagi S, et al. Thapsigargin is a broad-spectrum inhibitor of major human respiratory viruses: coronavirus, respiratory syncytial virus and influenza A virus. Viruses. 2021;13:234. doi:10.3390/v13020234.

[14] Shaban MS, Müller C, Mayr-Buro C, et al. Multi-level inhibition of coronavirus replication by chemical ER stress. Nat Commun. 2021;12:5536. doi:10.1038/s41467-021-25551-1.

[15] Kumar N, Khandelwal N, Kumar R, et al. Inhibitor of sarco/endoplasmic reticulum calcium-ATPase impairs multiple steps of paramyxovirus replication. Front Microbiol. 2019;10:209. doi:10.3389/fmicb.2019.00209.

[16] Li Y, Liu Y, Zhang Y, et al. In vitro and in vivo evaluation of thapsigargin as an antiviral agent against transmissible gastroenteritis virus. Vet Res. 2024;55:97. doi:10.1186/s13567-024-01359-x.

[17] Pellizzari-Delano IE, Tooley TH, Mondal D, et al. Chemical modulation of the unfolded protein response reveals an antiviral role for the PERK pathway in human coronavirus 229E infection. RSC Chem Biol. 2026;7:708–723. doi:10.1039/D5CB00242G.

[18] Cui R, Wang Y, Wang L, et al. Cyclopiazonic acid, an inhibitor of calcium-dependent ATPases with antiviral activity against human respiratory syncytial virus. Antiviral Res. 2016;132:38–45. doi:10.1016/j.antiviral.2016.05.010.

[19] Wong VKW, Li T, Law BYK, et al. Saikosaponin-d, a novel SERCA inhibitor, induces autophagic cell death in apoptosis-defective cells. Cell Death Dis. 2013;4:e720. doi:10.1038/cddis.2013.217.

[20] Mengeste AM, Lund J, Katare P, et al. The small molecule SERCA activator CDN1163 increases energy metabolism in human skeletal muscle cells. Curr Res Pharmacol Drug Discov. 2021;2:100060. doi:10.1016/j.crphar.2021.100060.

[21] Xu C, Ma H, Inesi G, Al-Shawi MK, Toyoshima C. Specific structural requirements for the inhibitory effect of thapsigargin on the Ca^2^ ATPase SERCA. J Biol Chem. 2004;279:17973–17979. doi:10.1074/jbc.M313263200.

[22] Nielsen SF, Thastrup O, Pedersen R, Olsen CE, Christensen SB. Structure-activity relationships of analogues of thapsigargin modified at O-11 and O-12. J Med Chem. 1995;38:272–276. doi:10.1021/jm00002a009.

[23] Ali H, Christensen SB, Foreman JC, Pearce FL, Piotrowski W, Thastrup O. The ability of thapsigargin and thapsigargicin to activate cells involved in the inflammatory response. Br J Pharmacol. 1985;85:705–712. doi:10.1111/j.1476-5381.1985.tb10567.x.

[24] Xie Y, et al. Design and development of an oral remdesivir derivative VV116 against SARS-CoV-2. Cell Res. 2021;31:1212–1214. doi:10.1038/s41422-021-00570-1.

[25] Wang H, Yi H, Hu T, Tian G, Xie Y, Zheng W, Shen J. Deuremidevir hydrobromide (VV116) is a promising antiviral against human metapneumovirus. Virus Res. 2026;368:199733. doi:10.1016/j.virusres.2026.199733.

[26] de Graaf M, Herfst S, Schrauwen EJA, van den Hoogen BG, Osterhaus ADME, Fouchier RAM. An improved plaque reduction virus neutralization assay for human metapneumovirus. J Virol Methods. 2007;143:169–174. doi:10.1016/j.jviromet.2007.03.005.

[27] Rihn SJ, Merits A, Bakshi S, Turnbull ML, Wickenhagen A, Alexander AJT, et al. A plasmid DNA-launched SARS-CoV-2 reverse genetics system and coronavirus toolkit for COVID-19 research. PLoS Biol. 2021;19(2):e3001091. doi:10.1371/journal.pbio.3001091.

[28] Chang C.-W. et al. A newly engineered A549 cell line expressing ACE2 and TMPRSS2 is highly permissive to SARS-CoV-2, including the delta and omicron variants. Viruses. 2022;14:1369. doi:10.3390/v14071369.

[29] Al-Mhanawi B, et al. Protocol for generating embedding-free brain organoids enriched with oligodendrocytes. STAR Protoc. 2023;4(4):102725. doi:10.1016/j.xpro.2023.102725.

[30] Ravlo E, Ianevski A, Schjølberg JO, et al. Synergistic combination of orally available safe-in-man pleconaril, AG7404, and mindeudesivir inhibits enterovirus infections in human cell and organoid cultures. Cell Mol Life Sci. 2025;82(1):57. doi:10.1007/s00018-025-05581-4. PMID:39843710.

[31] Petakh P, Ravlo E, Pan Q, Bruzzone R, Oksenych V, Vähä-Koskela M, Kamyshnyi O, Kainov DE. Standardizing antiviral response metrics for mono- and combination therapies in acute, chronic and latent viral infections. Virol J. 2026 May 25;23(1):132. doi:10.1186/s12985-026-03202-5.

[32] Liberzon A, Birger C, Thorvaldsdóttir H, et al. The Molecular Signatures Database (MSigDB) hallmark gene set collection. Cell Syst. 2015;1:417–425. doi:10.1016/j.cels.2015.12.004. Gene definitions: MSigDB 2025.1.Hs.

[33] Subramanian A, Tamayo P, Mootha VK, et al. Gene set enrichment analysis: a knowledge-based approach for interpreting genome-wide expression profiles. Proc Natl Acad Sci USA. 2005;102:15545–15550. doi:10.1073/pnas.0506580102.

[34] Kankainen M, Gopalacharyulu P, Holm L, Oresic M. MPEA—metabolite pathway enrichment analysis. Bioinformatics. 2011;27(13):1878–1879. doi:10.1093/bioinformatics/btr278.

[35] Andersen PI, Krpina K, Ianevski A, et al. Novel antiviral activities of obatoclax, emetine, niclosamide, brequinar, and homoharringtonine. Viruses. 2019;11(10):964. doi:10.3390/v11100964.

[36] Oksenych V, Kainov DE. Therapeutic virotyping for antiviral combination design. Cell Mol Life Sci. Published 9 November 2026. doi:10.1007/s00018-026-06509-2.

[37] Zhang R, Zhang Y, Zheng W, Shang W, Wu Y, Li N, Xiong J, Jiang H, Shen J, Xiao G, Xie Y, Zhang L. Oral remdesivir derivative VV116 is a potent inhibitor of respiratory syncytial virus with efficacy in mouse model. Signal Transduction and Targeted Therapy. 2022;7(1):123. doi:10.1038/s41392-022-00963-7.

[38] Qian HJ, Wang Y, Zhang MQ, Xie YC, Wu QQ, Liang LY, Cao Y, Duan HQ, Tian GH, Ma J, Zhang ZB, Li N, Jia JY, Zhang J, Aisa HA, Shen JS, Yu C, Jiang HL, Zhang WH, Wang Z, Liu GY. Safety, tolerability, and pharmacokinetics of VV116, an oral nucleoside analog against SARS-CoV-2, in Chinese healthy subjects. Acta Pharmacologica Sinica. 2022;43(12):3130–3138. doi:10.1038/s41401-022-00895-6.

[39] Cao Z, Gao W, Bao H, Feng H, Mei S, Chen P, Gao Y, Cui Z, Zhang Q, Meng X, Gui H, Wang W, Jiang Y, Song Z, Shi Y, Sun J, Zhang Y, Xie Q, Xu Y, Ning G, Gao Y, Zhao R. VV116 versus nirmatrelvir-ritonavir for oral treatment of Covid-19. New England Journal of Medicine. 2023;388(5):406–417. doi:10.1056/NEJMoa2208822.

[40] Mahalingam D, Wilding G, Denmeade S, Sarantopoulas J, Cosgrove D, Cetnar J, Azad N, Bruce J, Kurman M, Allgood VE, Carducci M. Mipsagargin, a novel thapsigargin-based PSMA-activated prodrug: results of a first-in-man phase I clinical trial in patients with refractory, advanced or metastatic solid tumours. British Journal of Cancer. 2016;114(9):986–994. doi:10.1038/bjc.2016.72.

