## Supplementary material for "Thapsigargin induces antiviral responses and limits human metapneumovirus spread from infected to non-infected cells": Supp

**Supplementary data**

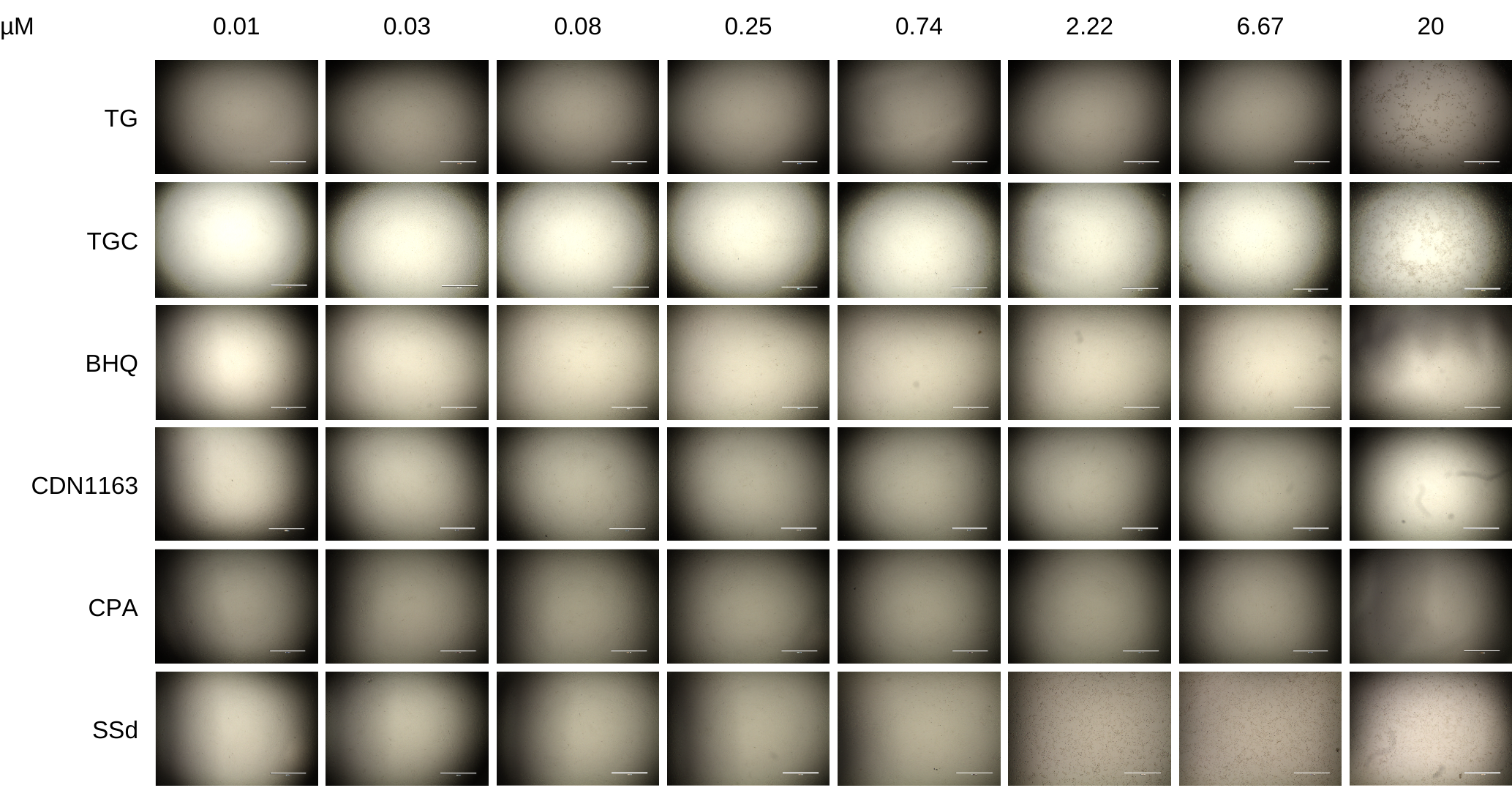

**Figure S1.** RPE bright-field images corresponding to Figure 1B. Matched bright-field fields from the original concentration-series montage. Rows: TG, TGC, BHQ, CDN1163, CPA and saikosaponin D (SSd). Columns: 0.01, 0.03, 0.08, 0.25, 0.74, 2.22, 6.67 and 20 µM. The experimental image pixels and scale bars are retained; fluorescence fields remain in main Figure 1B.

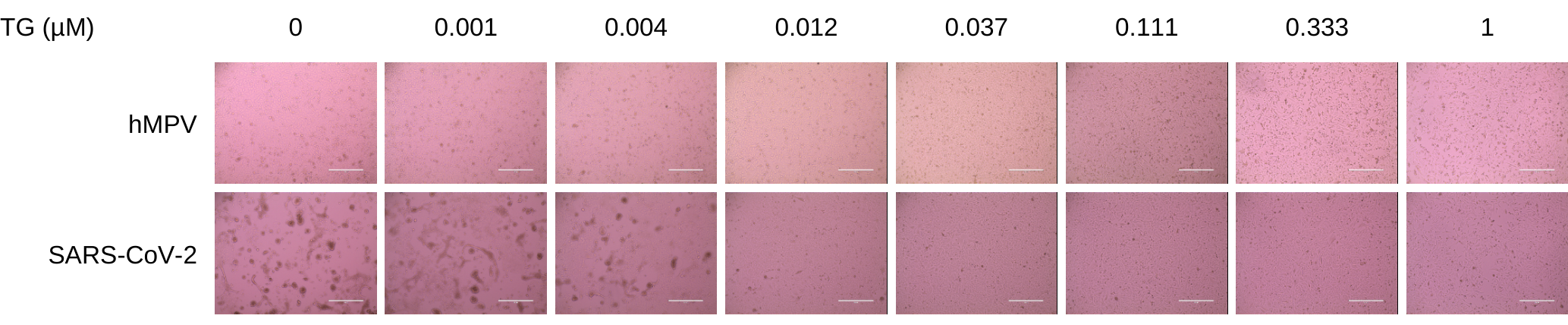

**Figure S2.** A549-ACE2 bright-field images corresponding to Figure 2A. Matched fields of cultures exposed to hMPV-GFP (upper row) or SARS-CoV-2-mCherry (lower row), at MOI 0.01 and 72 h post-infection. Columns: TG at 0, 0.001, 0.004, 0.012, 0.037, 0.111, 0.333 and 1 µM. Original pixels, pseudocolour and scale bars are retained; fluorescence fields remain in main Figure 2A and viability is shown in Figure 2B.

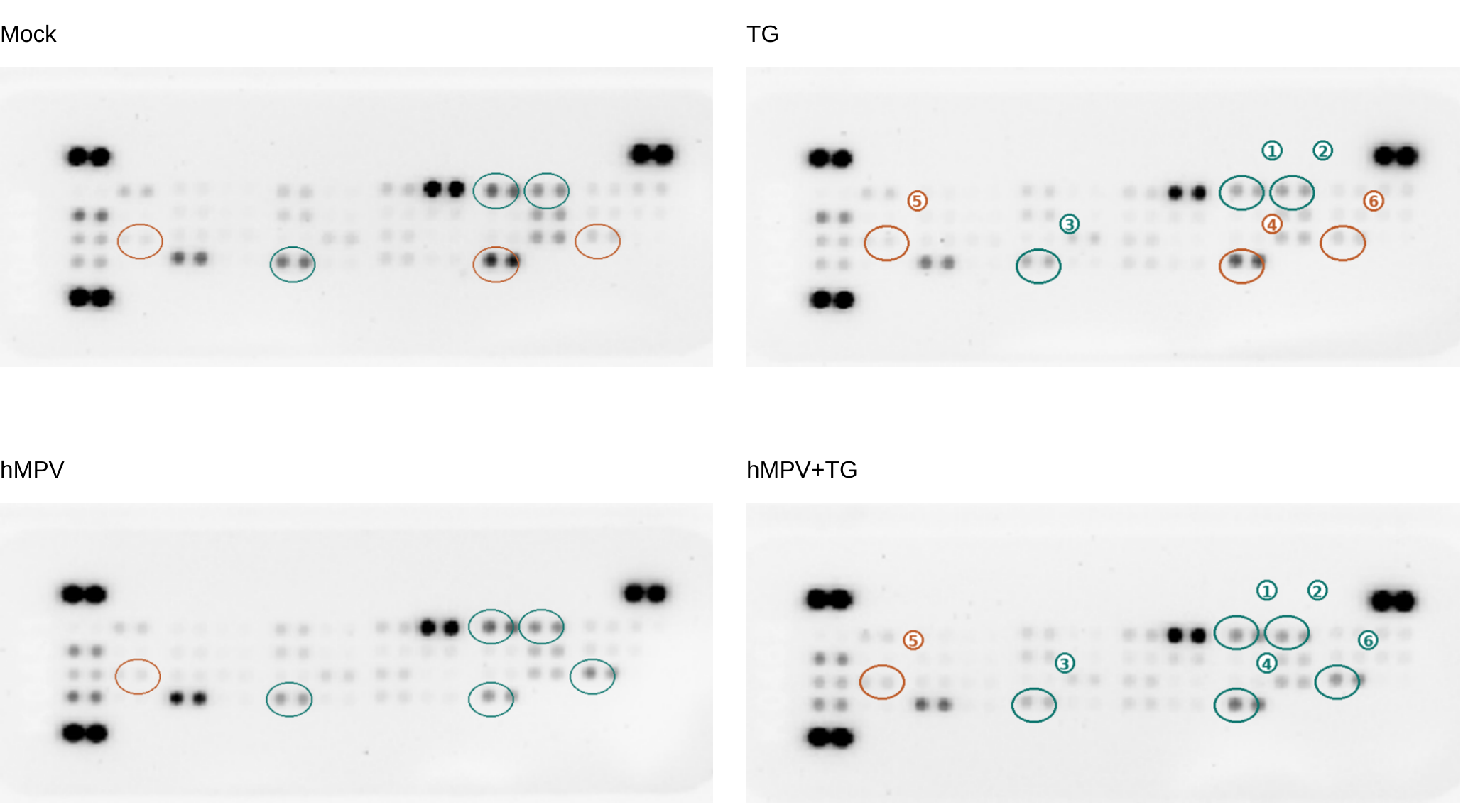

**Figure S3.** Human NFκB pathway array (ARY029): selected ≥2-fold changes.

| Analyte | Spot pair | log₂(TG / Mock) | log₂((TG+hMPV) / hMPV) |
| --- | --- | --- | --- |
| IκBα | B17-B18 | +0.17 | +2.17 |
| IκBε | B19-B20 | +0.19 | +1.22 |
| TNF RI | E9-E10 | +0.44 | +1.81 |
| TRAIL R2 | E17-E18 | −1.72 | +1.70 |
| NFκB2 | D3-D4 | −1.61 | −0.36 |
| STAT1 p91 | D21-D22 | −0.73 | +1.07 |

Selection: |log₂ ratio| ≥1 in at least one infection-matched comparison, with both signals above the retained 1%-of-reference display filter in the qualifying comparison. Values in the other background are shown for context; “low” is not converted into a fold change. One membrane per condition; printed spot pairs are technical duplicates.

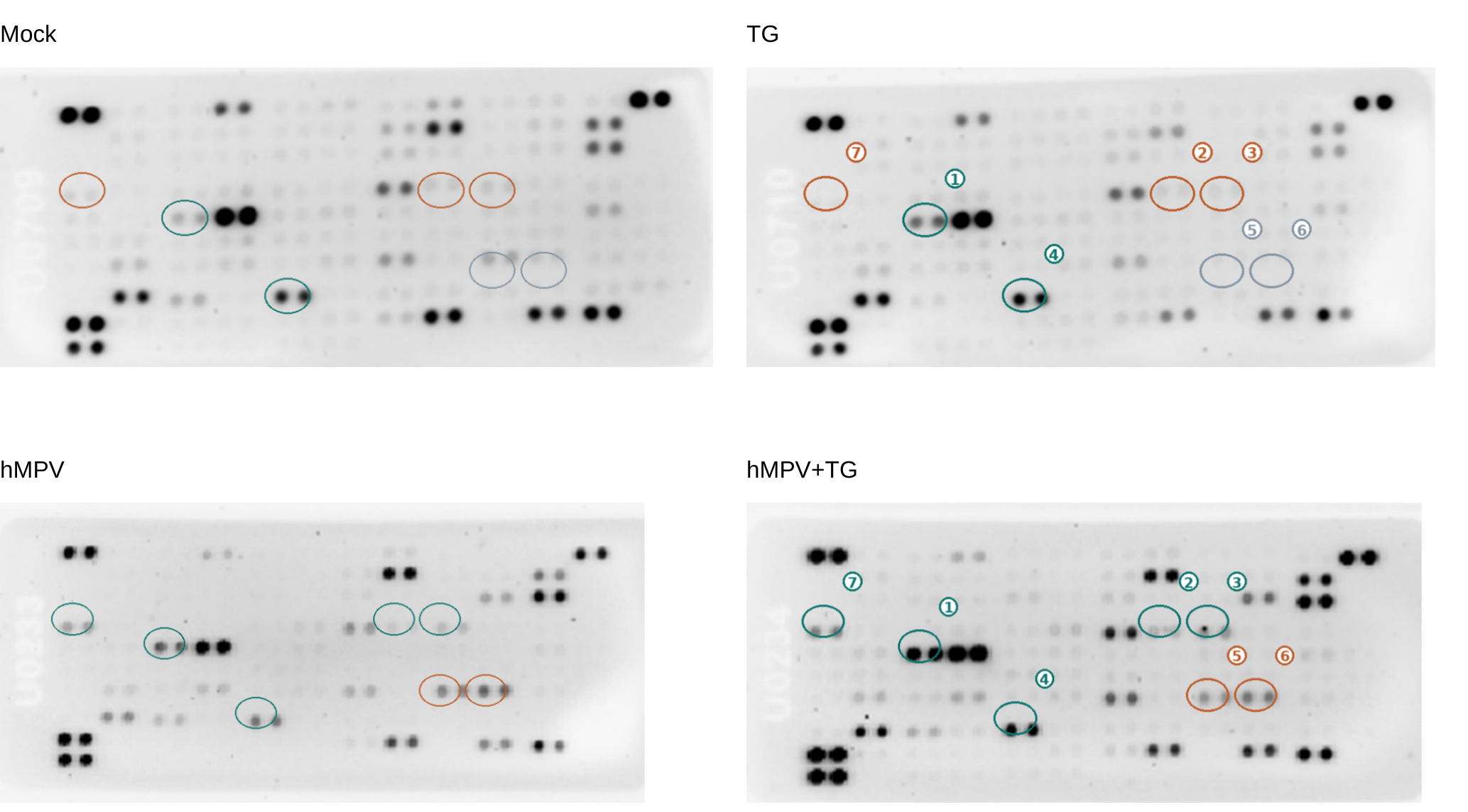

**Figure S4.** Human XL cytokine array (ARY022B): selected ≥2-fold changes.

| Analyte | Spot pair | log₂(TG / Mock) | log₂((TG+hMPV) / hMPV) |
| --- | --- | --- | --- |
| IL-6 | E5-E6 | +1.68 | +1.37 |
| IL-1α | D15-D16 | −0.12 | +1.90 |
| IL-1β | D17-D18 | −0.72 | +1.85 |
| Pentraxin 3 | H9-H10 | +0.34 | +2.32 |
| MIP-1α/β | G17-G18 | low | −1.26 |
| MIP-3α | G19-G20 | low | −1.08 |
| GROα | D1-D2 | −1.06 | +1.12 |

Selection: |log₂ ratio| ≥1 in at least one infection-matched comparison, with both signals above the retained 1%-of-reference display filter in the qualifying comparison. Values in the other background are shown for context; “low” is not converted into a fold change. One membrane per condition; printed spot pairs are technical duplicates.

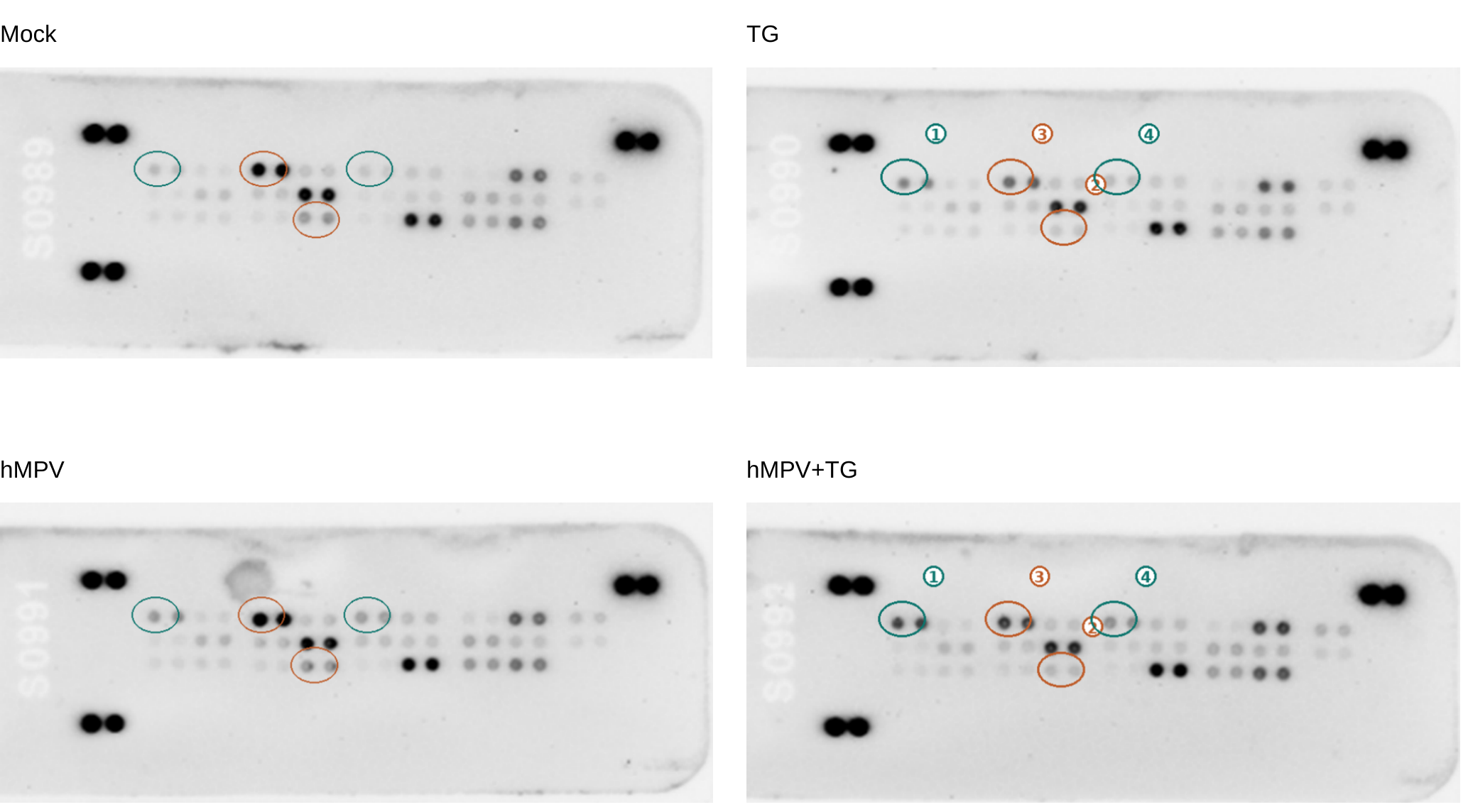

**Figure S5.** Human cell stress array (ARY018): selected ≥2-fold changes.

| Analyte | Spot pair | log₂(TG / Mock) | log₂((TG+hMPV) / hMPV) |
| --- | --- | --- | --- |
| ADAMTS1 | B3-B4 | +1.30 | +1.22 |
| PON2 | D9-D10 | −1.43 | −1.24 |
| CA9 | B7-B8 | −1.20 | −0.70 |

Selection: |log₂ ratio| ≥1 in at least one infection-matched comparison, with both signals above the retained 1%-of-reference display filter in the qualifying comparison. Values in the other background are shown for context; “low” is not converted into a fold change. One membrane per condition; printed spot pairs are technical duplicates.

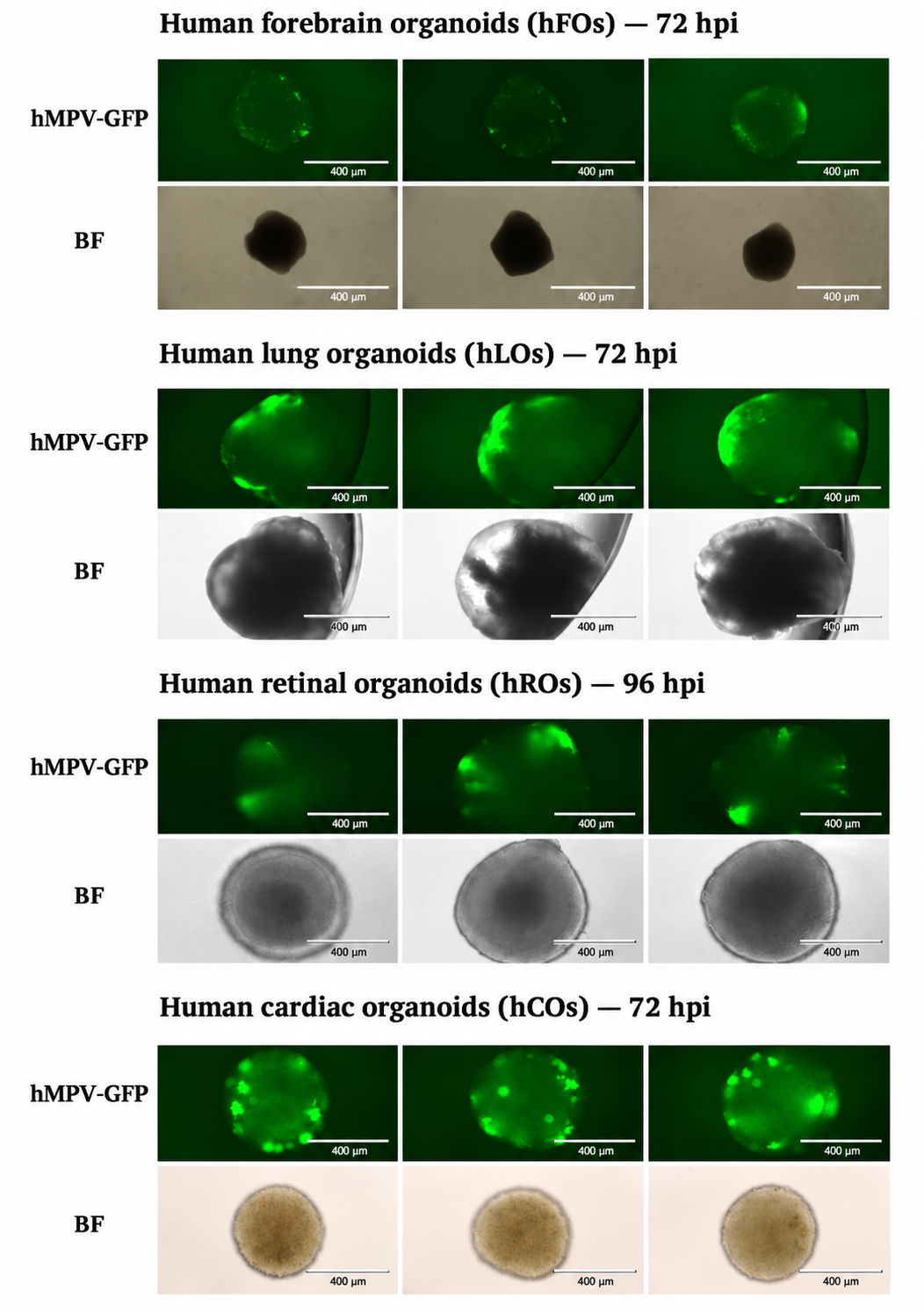

**Figure S6**. **hMPV-GFP reporter expression in human lung, forebrain, retinal and cardiac organoids.** Representative paired GFP fluorescence and bright-field/transmitted-light images of hMPV-GFP-infected human lung organoids (hLOs), forebrain organoids (hFOs), and cardiac organoids (hCOs) at 72 h post-infection (hpi), and human retinal organoids (hROs) at 96 hpi.

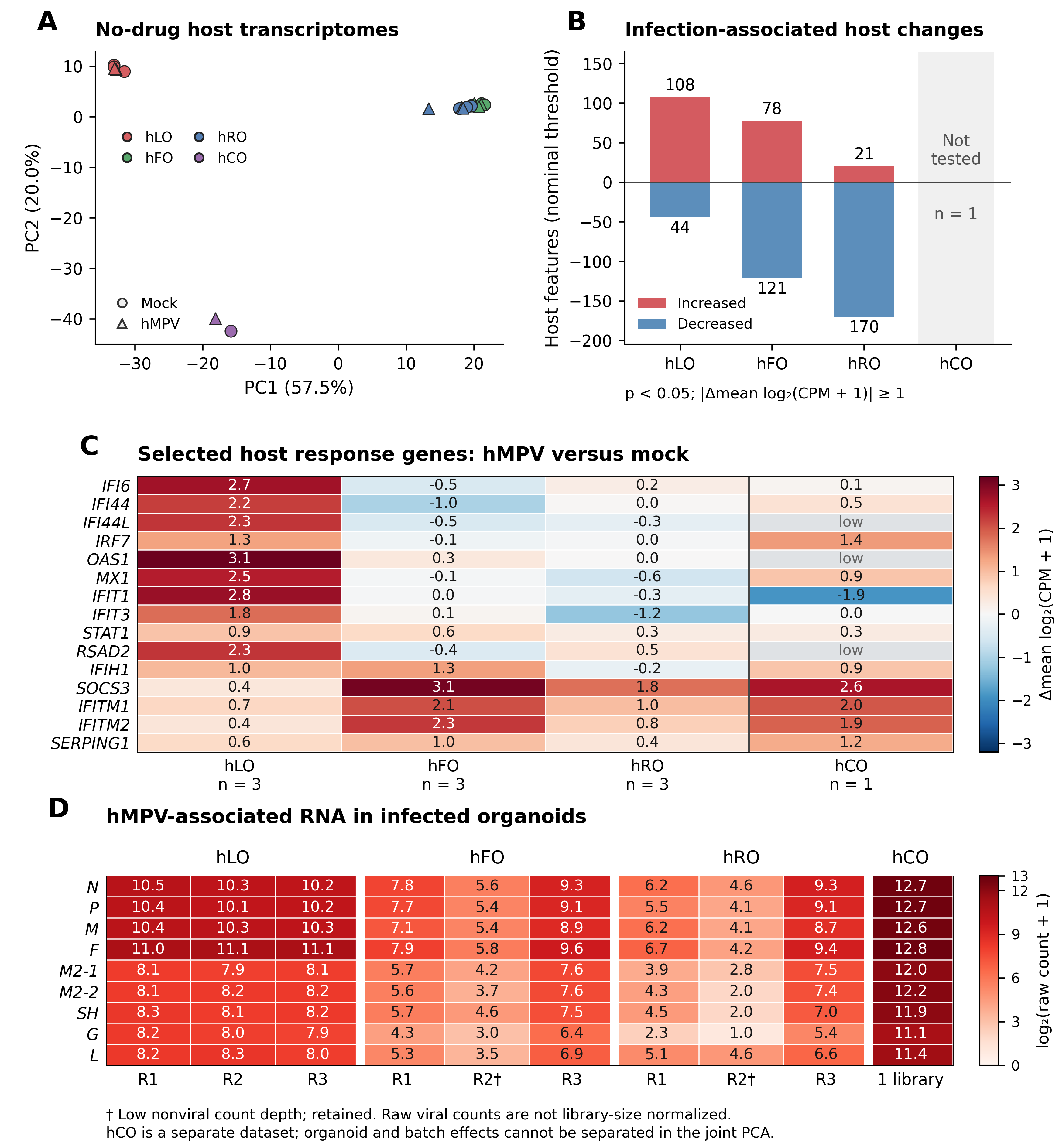

**Figure S7.** Host transcriptional responses and hMPV-associated RNA in lung, forebrain, retinal and cardiac organoids. (A) Joint no-drug PCA of mock and hMPV-exposed hLO, hFO and hRO (n = 3 per condition) and hCO (n = 1 per condition), using the 1,000 most variable shared host features after log₂(CPM + 1) transformation, centring and scaling. Cardiac data were supplied separately; tissue and dataset effects are confounded. (B) Infection-associated host-feature counts in hLO, hFO and hRO: ≥1 CPM in at least three of six libraries, two-sided Welch nominal p < 0.05 and absolute mean change ≥1 log₂ unit. hCO was not tested. (C) Selected host genes, shown as infected-minus-mock mean log₂(CPM + 1) differences. Grey hCO cells have fewer than 10 raw counts in both libraries. (D) Nine viral features (N, P, M, F, M2-1, M2-2, SH, G and L) in infected samples, shown as log₂(raw count + 1) on a common 0–13 scale. Daggers mark low-depth hFO R2 and hRO R2 libraries. hFO is labelled hVFO in the source dataset.

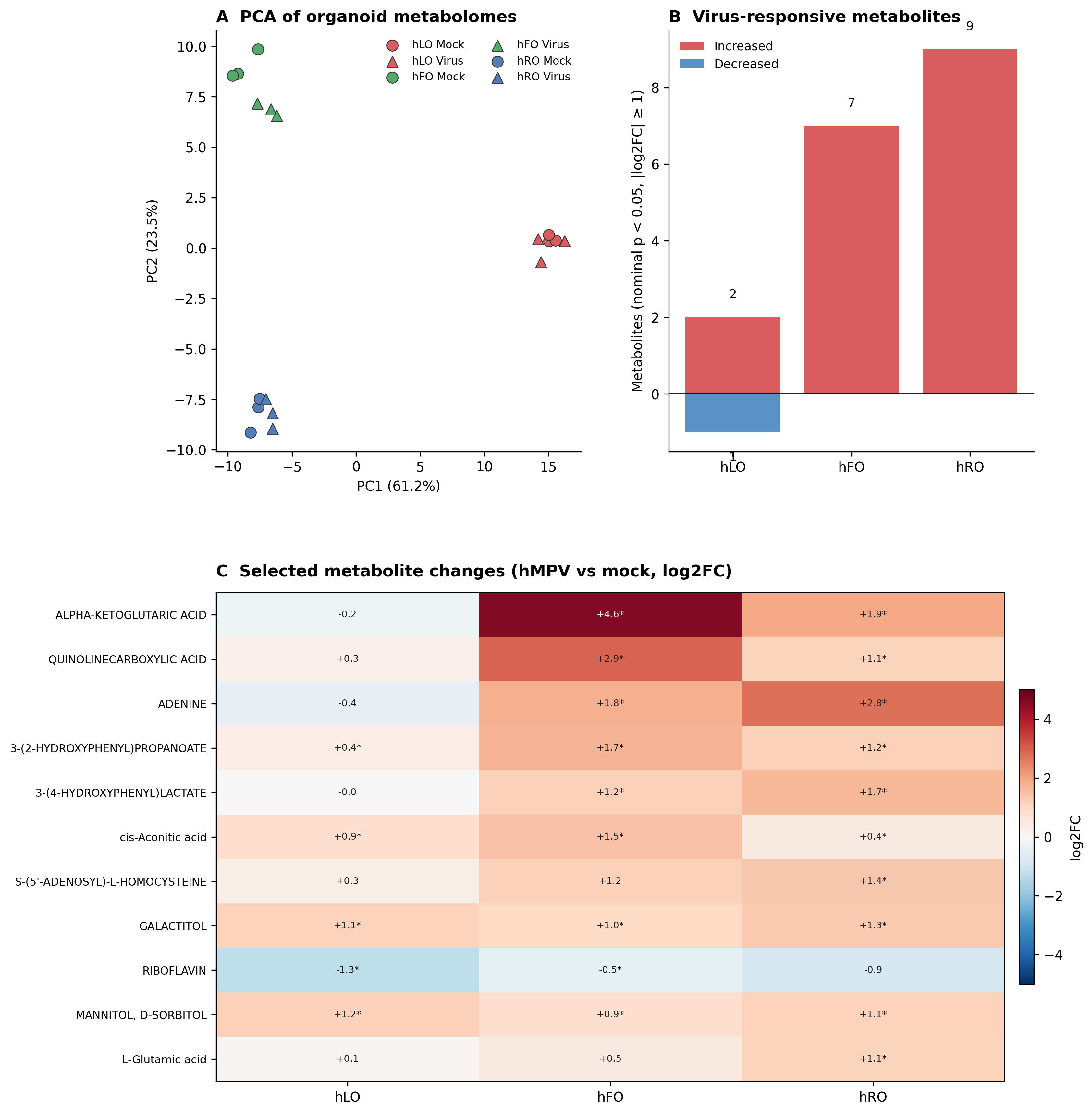

**Figure S8.** Metabolic responses to human metapneumovirus infection in lung, forebrain and retinal organoids. (A) PCA of metabolomic profiles from mock- and hMPV-infected human lung (hLO), forebrain (hFO) and retinal (hRO) organoids (n = 3 per condition). (B) Numbers of increased and decreased metabolites (nominal *p* < 0.05, |log₂FC| ≥ 1). (C) Heatmap of selected metabolites showing log₂ fold changes in hMPV-infected versus mock-treated organoids. Red and blue indicate increased and decreased abundance, respectively.

**Table S1.** Exploratory MIN single-agent GFP analysis in RPE cells

| **MIN (µM); TG = 0** | **Threshold 20: GFP (%)** | **Threshold 35: GFP (%)** | **Threshold 50: GFP (%)** |
| --- | --- | --- | --- |
| 0 | 100.00 | 100.00 | 100.00 |
| 0.008 | 88.42 | 88.64 | 89.14 |
| 0.04 | 92.05 | 91.58 | 91.28 |
| 0.2 | 102.82 | 101.69 | 101.34 |
| 1 | 43.82 | 42.81 | 41.86 |
| 5 | 3.05 | 2.48 | 2.24 |

The apparent 50% reporter midpoint was interpolated between 0.2 and 1 µM MIN on the log-concentration scale. The resulting midpoints were 0.845, 0.822 and 0.802 µM at thresholds 20, 35 and 50, respectively; approximately 0.82 µM is the retained exploratory summary.

**Table S2.** Antiviral reporter potency and cytotoxicity estimates for the study compounds

| **Compound** | **Model / source** | **EC₅₀ or apparent reporter midpoint (µM)** | **CC₅₀ (µM)** | **SI** | **Evidence** |
| --- | --- | --- | --- | --- | --- |
| Thapsigargin (TG) | RPE; present study | <0.03ᵃ | ≈4.7ᵇ | NR | Provisional potency |
| Thapsigargicin (TGC) | RPE; present study | <0.03ᵃ | ≈12.8ᵇ | NR | Provisional potency |
| Cyclopiazonic acid (CPA) | RPE; present study | ND | >20ᵇ | NR | No fitted antiviral response |
| 2,5-Di-tert-butylhydroquinone (BHQ) | RPE; present study | ND | >20ᵇ | NR | No fitted antiviral response |
| Saikosaponin D (SSd) | RPE; present study | ND | ≈1.2ᵇ | NR | Reporter loss overlaps toxicity |
| CDN1163 | RPE; present study | ND | >20ᵇ | NR | Provisional potency |
| Mindeudesivir (MIN; VV116) | RPE; present study | ≈0.82ᶜ | >5ᵈ | NR | Image-derived MIN single-agent midpoint |
| MIN — external comparator | LLC-MK2; Wang et al. [25] | 0.79 ± 0.17 | 125.9 | 159.4 | Published values; not RPE data |

EC₅₀, half-maximal effective concentration; CC₅₀, half-maximal cytotoxic concentration; SI, selectivity index (CC₅₀/EC₅₀); ND, not determined; NR, not reported because the present data do not establish a validated matched EC₅₀ and CC₅₀ pair. Concentrations are in µM.

ᵃ The <0.03 µM values are provisional working estimates retained from the preliminary interpretation. The

ᵇ CC₅₀ were recovered from the mock-cell viability curves (Figure 1C). The 50% crossing lies between 2.22 and 6.67 µM for TG, between 6.67 and 20 µM for TGC, and between 0.74 and 2.22 µM for SSd. For CPA, BHQ and CDN1163, 50% loss was not observed at 20 µM.

ᶜ 50% GFP-signal midpoint for the TG-free MIN: 0.82 µM at the intermediate processing threshold, with 0.80-0.84 µM across thresholds.

ᵈ No 50% loss of mock-cell viability was apparent at the maximum MIN concentration of 5 µM in the TG-free.

The final row is literature context only [25].

**Table S3.** Compound identities and previously reported virus-associated context

| **Compound** | **Formula** | **Published context, excluding hMPV** | **Difference from TG** | **References** |
| --- | --- | --- | --- | --- |
| Thapsigargin (TG) | C₃₄H₅₀O₁₂ | Influenza A; RSV; HCoV-OC43/229E; SARS-CoV-2; MERS-CoV; PPRV; NDV; TGEV; PHEV | Reference thapsigane SERCA inhibitor | [12–17] |
| Thapsigargicin (TGC) | C₃₂H₄₆O₁₂ | None independently identified in the source literature search | Close TG analogue; shorter acyl substituent | [23] |
| Cyclopiazonic acid (CPA) | C₂₀H₂₀N₂O₃ | RSV-A/B; HPIV3 | Indole-tetramic acid scaffold | [18] |
| 2,5-Di-tert-butylhydroquinone (BHQ) | C₁₄H₂₂O₂ | RSV; inhibition in a comparator experiment | Non-thapsigane hydroquinone scaffold | [18] |
| Saikosaponin D (SSd) | C₄₂H₆₈O₁₃ | SERCA inhibition and autophagic cell death; virus-specific claims require separate sources | Triterpenoid saponin | [19] |
| N-(2-methylquinolin-8-yl)-4-(propan-2-yloxy)benzamide (CDN1163) | C₂₀H₂₀N₂O₂ | SERCA activation and cellular energy-metabolism effects; direct antiviral activity not established | SERCA activator, not inhibitor | [20] |

References correspond to the main manuscript. Figure 1A provides a descriptive summary; this table retains the full names and bibliographic context. Infection-associated host effects are not equated with direct antiviral activity.
